# Mitochondrial genomes place Strepsiptera with an aphid while nuclear genes place them with beetles: two new *Xenos* mitogenomes and a test of the conflict

**DOI:** 10.64898/2026.12.14.773877

**Authors:** Bia Park, Moon Bo Choi, Ui Wook Hwang

## Abstract

The position of Strepsiptera among holometabolous insects is a classic problem, and mitochondrial genomes place the order inconsistently. We sequenced nearly complete mitogenomes of *Xenos oxyodontes* Nakase & Kato and *X. moutoni* (du Buysson) (Xenidae), parasitoids of *Vespa* hornets in Korea, and analysed them with eight other strepsipteran mitogenomes and nuclear data from 23–34 insect genomes, with identical taxon sampling. Mitochondrial proteins, alone or with nuclear 18S/28S rRNA, placed Strepsiptera with an aphid and rejected Coleopterida (p-AU 2×10^−8^ to 5×10^−4^), whereas 219–220 nuclear genes recovered Coleopterida and rejected the alternatives tested (AU test). Nuclear genes recovered from reads of the two new species gave the same result, as did parsimony analyses of both data types. The mitochondrial matrix was 4.5 times more compositionally heterogeneous than the nuclear one, third codon positions were saturated and strepsipteran branches were twice the median length; neither site-heterogeneous mixture models nor Dayhoff recoding removed the artefact, and five further strepsipteran mitogenomes assembled from public reads did not change the placement. Gene orders suggest the trnS1–trnR adjacency as a candidate synapomorphy of the order, a trnL1 translocation shared by four lineages, and a tandem-duplication–random-loss-like reorganisation in *Stylops*. The two *Xenos* species differ by 9.7% in cox1 and markedly in their control regions, and a mitogenome deposited as *X.* cf. *moutoni* is identical to *X. yangi*. Strepsipteran 18S genes (3.2–3.4 kb) carry insertions at shared sites. Mitogenomes are informative for species limits and relationships within Strepsiptera, but nuclear data are required to place the order.

## 1. Introduction

Strepsiptera (twisted-wing parasites) are a small order of about 600 described species of obligate endoparasitoids of other insects (Kathirithamby, 1989; Pohl and Beutel, 2005). Their extreme morphology, including free-living adult males with halteres derived from the forewings and, in most families, neotenic females that remain inside the host, made their placement within Holometabola one of the longest-standing problems of insect systematics, the so-called ’Strepsiptera problem’ (Whiting et al., 1997; Huelsenbeck, 1998).

Molecular data have proved equally difficult. Early 18S/28S rDNA analyses grouped Strepsiptera with Diptera, a result later attributed to long-branch attraction (Huelsenbeck, 1998). Strepsipteran 18S rRNA genes are unusually long because of large insertions in variable regions (Gillespie et al., 2005), and both nuclear rDNA and mitochondrial genes underwent a burst of substitution early in the history of the order (McMahon et al., 2011). Nuclear genes and genome-scale data have since converged on a sister-group relationship between Strepsiptera and Coleoptera (Coleopterida) (Wiegmann et al., 2009; Niehuis et al., 2012; Boussau et al., 2014; Misof et al., 2014), although support was sensitive to model choice and taxon sampling, which Boussau et al. (2014) traced to long-branch attraction.

Mitochondrial genomes are widely used for insect phylogenetics and provide information on gene order, base composition and RNA structure (Cameron, 2014). For Strepsiptera, however, few have been published: *Xenos vesparum* Rossius (Carapelli et al., 2006), *Mengenilla australiensis* Kifune & Hirashima (McMahon et al., 2009), *Mengenilla moldrzyki* Pohl, Niehuis, Gloyna, Misof & Beutel (Niehuis et al., 2012), *Dipterophagus daci* Drew & Allwood (Towett-Kirui et al., 2022), *Xenos yangi* Dong, Liu, Mao, He & Li (Dong et al., 2022) and a mitogenome deposited as *X.* cf. *moutoni* (GenBank MW222190), together with recent mitochondrial contigs from whole-genome assemblies. Comparative analyses noted rearranged tRNA genes and strong compositional bias (McMahon et al., 2009), but the distribution of these changes across families has not been mapped onto a phylogeny, and how mitochondrial data behave when analysed with exactly the same taxa as nuclear data has not been tested directly.

*Xenos* Rossius parasitises social wasps. The species that attack *Vespa* hornets in East Asia were separated only recently, when Nakase and Kato (2013) used *cox1* sequences, morphology and host records to distinguish *X. moutoni* (du Buysson), which uses several *Vespa* species, from *X. oxyodontes* Nakase & Kato, which is nearly restricted to *Vespa analis* Fabricius and *Vespa simillima* Smith. Here we use nearly complete mitogenomes of these two species to address three systematic questions. First, when mitochondrial and nuclear matrices are built from exactly the same taxa, do they agree on the sister group of Strepsiptera, and if not, why? Second, which mitochondrial gene-order changes are informative within the order once they are mapped onto a phylogeny? Third, do mitogenomes support the species limits of hornet-associated *Xenos* and the identity of published *Xenos* sequences? We also describe the composition, codon usage, tRNA and rRNA structures and control regions of the two genomes, and re-examine the length of strepsipteran 18S rRNA using recent genome assemblies.

## 2. Materials and methods

### 2.1 Specimens, sequencing and assembly

Specimens of *Xenos oxyodontes* (voucher Ves54377) and *X. moutoni* (voucher Ves57876) were adult females collected by Moon Bo Choi from parasitised hornets (Hymenoptera: Vespidae) in the Republic of Korea. Ves54377 came from *Vespa analis* collected between 8 August and 5 September 2023 at Munhye-ri, Galmal-eup, Cheorwon-gun, Gangwon-do (38°11′56.40″ N, 127°23′33.50″ E), and Ves57876 from *Vespa crabro* Linnaeus collected on 12 September 2023 at Yongmi-ri, Gwangtan-myeon, Paju-si, Gyeonggi-do (37°44′5.39″ N, 126°53′18.04″ E). Vouchers were deposited in the Lab of Evolutionary Genomics of Organelles (LEGO), Kyungpook National University, Daegu, Republic of Korea, under accession numbers LEGOA050013 (Ves54377, *X. oxyodontes*) and LEGOA050012 (Ves57876, *X. moutoni*). The two species are not protected, and no collection permit was required. Specimens were collected and identified by Moon Bo Choi using the keys of Nakase and Kato (2013) and Benda et al. (2022), as applied to the same two species in Korea by Kim et al. (2025). Voucher, host, locality, identifier and depository data are listed in Table 1.

**Table 1.** Specimens used for the new mitogenomes of *Xenos oxyodontes* and *X. moutoni*. Both specimens are adult females and were collected from parasitised hornets; no collection permit was required. LEGO, Lab of Evolutionary Genomics of Organelles, Kyungpook National University, Daegu, Republic of Korea.

| **Species** | **Voucher (depository)** | **Host** | **Locality, coordinates and date** | **Collected and identified by; identification literature** | **GenBank** |
|---|---|---|---|---|---|
| *Xenos oxyodontes* Nakase & Kato | Ves54377 (LEGO, LEGOA050013) | *Vespa analis* Fabricius | Republic of Korea, Gangwon-do, Cheorwon-gun, Galmal-eup, Munhye-ri, San 140-3; 38°11′56.40″ N, 127°23′33.50″ E; 8 Aug–5 Sep 2023 | Moon Bo Choi; Nakase and Kato (2013), Benda et al. (2022); Kim et al. (2025) | QB503846 |
| *Xenos moutoni* (du Buysson) | Ves57876 (LEGO, LEGOA050012) | *Vespa crabro* Linnaeus | Republic of Korea, Gyeonggi-do, Paju-si, Gwangtan-myeon, Yongmi-ri 250-1; 37°44′5.39″ N, 126°53′18.04″ E; 12 Sep 2023 | Moon Bo Choi; Nakase and Kato (2013), Benda et al. (2022); Kim et al. (2025) | QB503845 |

Genomic DNA was extracted by Bia Park using a CTAB-based protocol (Doyle and Doyle, 1987). Whole-genome sequencing libraries were prepared with the TruSeq DNA Nano 550bp kit and sequenced on an Illumina NovaSeq X Plus platform (2 × 151 bp paired-end) by JS Link (Republic of Korea). Basecalling and FASTQ conversion were performed with bclconvert v4.4.4, and read quality was assessed with FastQC v0.11.9. Sequencing generated 306,649,078 pass-filter reads (46.30 Gb; Q30 = 92.09%, mean Q = 39.01) for *X. oxyodontes* (SRR42172601) and 153,644,364 pass-filter reads (23.20 Gb; Q30 = 93.31%, mean Q = 39.33) for *X. moutoni* (SRR42165594). Mitochondrial genomes were assembled de novo by Bia Park with NOVOPlasty (Dierckxsens et al., 2017). The assembled contigs were the reverse complement of the conventional J-strand and were reverse-complemented and rotated to begin at trnQ. In both species the two contig ends had been joined within a (TA) _n_ microsatellite of the control region (CR); the CR lengths are therefore minimum estimates and the CR–trnQ junction is unresolved. Data were analysed on a server provided by the Research Support Center for Bio-Bigdata Analysis and Utilization of Biological Resources, Soonchunhyang University, Republic of Korea.

Additional strepsipteran mitogenomes. To extend taxon sampling within Strepsiptera, mitochondrial sequences were recovered from public data. Paired-end Illumina reads were taken from ENA for *X. vesparum* (SRR1784860), *Stylops ater* Reichert (SRR14539481; deposited as *S. muelleri* Borchert, a name treated as a junior synonym of *S. ater* by Lähteenaro et al., 2024) and *Stylops* sp. 1 (SRR33345358); the reads were downloaded as partial files (at most the first 2–3 GB of each compressed mate). Three further runs gave sequences identical to published mitogenomes (*X.* cf. *moutoni* SRR13154212 = *X. yangi*; *Xenos peckii* Kirby SRR27912019 = CM079275; *Dipterophagus daci* SRR13331007 = NC_058598) and were not used. Mitogenomes were assembled with GetOrganelle (Jin et al., 2020; animal_mt database; SPAdes 4.3.0 (Prjibelski et al., 2020), Bowtie2 2.5.5 (Langmead and Salzberg, 2012); k = 21–105, up to 10 extension rounds, up to 10^7^ read pairs), seeded with 300 strepsipteran cox1 sequences and the mitochondrial contigs of two HiFi-assembled strepsipterans, because the default animal seeds were too distant. For *Elenchus koebelei* (Pierce) (SRR37329080; PRJNA1427140) and *Elenchus* sp. TOL-BGEP-106_C11 (ERR17729911; PRJEB120843), PacBio HiFi reads were assembled with hifiasm 0.25 (Cheng et al., 2021; -f0) and the contig matching strepsipteran cox1 (minimap2; Li, 2018) was taken as mitochondrial. The *E. koebelei* contig was later reassembled: HiFi reads of SRR37329080 that mapped to the earlier contig (≥2 kb alignment) were re-assembled with hifiasm (-l0 -f0), which gave a circular contig of 17,471 bp (A+T 84.9%) that contains the earlier 13.6-kb sequence (99.96% identity); the second run (SRR37329079) did not close and was not used. Circularity of the other assemblies was not tested; their protein-coding genes were located by TBLASTN (Altschul et al., 1997) and used only in the phylogenetic analyses.

### 2.2 Annotation

Genes were annotated with MITOS2 (Donath et al., 2019) on the Galaxy Europe server (Galaxy Community, 2022) using the invertebrate mitochondrial genetic code (table 5) and the RefSeq89 Metazoa reference. tRNA genes were checked with ARAGORN (Laslett and Canbäck, 2004; options -mt -gc5). Protein-coding gene (PCG) boundaries were compared with *X. yangi* (OK329871) and *X. vesparum* (DQ364229). This added atp8 and trnG, which MITOS2 had missed, and corrected cox3, which MITOS2 had run into trnG. Where a PCG overlapped the downstream tRNA by more than 20 bp, its 3′ end was trimmed to the tRNA boundary and an incomplete stop codon (T-- or TA-) was assumed. The start of nad4l was moved to an in-frame ATA that removes a 22-bp overlap with trnT and gives the same length as in *X. yangi*. All PCGs were checked for internal stop codons.

trnI and trnM were searched for by BLASTN of the *X. yangi* genes, by ARAGORN with relaxed settings (-ps) on the CR and the CR–nad2 junction, and with covariance models built in Infernal 1.1 (Nawrocki and Eddy, 2013) from 15 trnI and 16 trnM sequences of 25 insect mitogenomes.

### 2.3 Base composition, codon usage and selection

A+T content and skews (AT-skew = (A−T)/(A+T), GC-skew = (G−C)/(G+C); Perna and Kocher, 1995) were computed for the whole genome, gene classes, the CR and each codon position of J- and N-strand PCGs. Relative synonymous codon usage (RSCU) was computed from all PCGs excluding stop codons. Nonsynonymous (Ka) and synonymous (Ks) distances were estimated with the Nei–Gojobori method (Nei and Gojobori, 1986) as implemented in Biopython (Cock et al., 2009; codon table 5) for each PCG and each pair among *X. oxyodontes*, *X. moutoni* and *X. yangi*, after protein alignment with MAFFT and back-translation.

### 2.4 tRNA and rRNA secondary structure

tRNA cloverleaf structures were taken from ARAGORN (bracket output) for each Table 2 tRNA with 12 bp of flanking sequence. ARAGORN delimits each tRNA from the folded structure, so the lengths in Table S4 and Figs S8 and S9 differ from the annotated coordinates in Table 2 by up to 8 bp. For 12S (rrnS) and 16S (rrnL), comparative models were derived from the Comparative RNA Web (CRW) site (Cannone et al., 2002): six insect mitochondrial SSU models (*Apis mellifera* Linnaeus, *Drosophila yakuba* Burla, *Drosophila virilis* Sturtevant, *Anopheles gambiae* Giles, *Anopheles quadrimaculatus* Say, *Locusta migratoria* (Linnaeus)) and five LSU models (*A. mellifera*, *Drosophila melanogaster* Meigen, *D. yakuba*, *Aedes albopictus* (Skuse), *L. migratoria*). Each template set was aligned with the two *Xenos* sequences and *X. yangi* (MAFFT local-pair). Template base pairs were mapped through alignment columns, kept if canonical (Watson–Crick or G·U) in the target and supported by at least two templates, and resolved into a non-crossing set by vote. Unpaired regions were then filled with constrained minimum-free-energy folding in ViennaRNA (Lorenz et al., 2011). Structures were drawn with the RNApuzzler layout (Wiegreffe et al., 2019); only template-supported pairs were scored for compensatory (CBC) and hemi-compensatory (hemi-CBC) changes between the two species.

**Table 2.** Annotation of the mitochondrial genomes of *Xenos oxyodontes* (columns 3–6) and *X. moutoni* (columns 7–10). Strand: +, J-strand; −, N-strand. Codons, start/stop codon for protein-coding genes (T--/TA-, incomplete stop codons); anticodon for tRNAs. IGS, intergenic spacer (+) or overlap (−) relative to the preceding gene. trnI and trnM were not detected; in *X. yangi* they lie in the CR–trnQ junction that is unresolved in both assemblies.

| **Gene** | **Strand** | **Position** | **Size (bp)** | **Codons/ anticodon** | **IGS** | **Position** | **Size (bp)** | **Codons/ anticodon** | **IGS** |
|---|---|---|---|---|---|---|---|---|---|
| trnQ | − | 1–70 | 70 | TTG |  | 1–70 | 70 | TTG |  |
| nad2 | + | 88–993 | 906 | ATT/TAA | 17 | 87–995 | 909 | ATT/TAA | 16 |
| trnW | + | 992–1052 | 61 | TCA | -2 | 994–1054 | 61 | TCA | -2 |
| trnC | − | 1052–1112 | 61 | GCA | -1 | 1054–1117 | 64 | GCA | -1 |
| trnY | − | 1112–1176 | 65 | GTA | -1 | 1117–1181 | 65 | GTA | -1 |
| cox1 | + | 1169–2686 | 1518 | ATT/TAA | -8 | 1174–2691 | 1518 | ATT/TAA | -8 |
| trnL2 | + | 2682–2742 | 61 | TAA | -5 | 2687–2746 | 60 | TAA | -5 |
| cox2 | + | 2743–3398 | 656 | ATA/TA- | 0 | 2747–3402 | 656 | ATA/TA- | 0 |
| trnK | + | 3399–3460 | 62 | CTT | 0 | 3403–3464 | 62 | CTT | 0 |
| trnD | + | 3459–3525 | 67 | GTC | -2 | 3463–3523 | 61 | GTC | -2 |
| atp8 | + | 3526–3675 | 150 | ATT/TAA | 0 | 3524–3673 | 150 | ATT/TAA | 0 |
| atp6 | + | 3669–4304 | 636 | ATG/TAA | -7 | 3667–4308 | 642 | ATG/TAA | -7 |
| cox3 | + | 4304–5057 | 754 | ATG/T-- | -1 | 4308–5061 | 754 | ATG/T-- | -1 |
| trnG | + | 5057–5120 | 64 | TCC | -1 | 5061–5124 | 64 | ACC | -1 |
| nad3 | + | 5132–5482 | 351 | ATA/TAA | 11 | 5392–5745 | 354 | ATA/TAA | 267 |
| trnS1 | + | 5466–5523 | 58 | TCT | -17 | 5735–5790 | 56 | TCT | -11 |
| trnR | + | 5528–5591 | 64 | TCG | 4 | 5795–5860 | 66 | TCG | 4 |
| trnN | + | 5589–5653 | 65 | GTT | -3 | 5858–5922 | 65 | GTT | -3 |
| trnE | + | 5653–5712 | 60 | TTC | -1 | 5922–5982 | 61 | TTC | -1 |
| trnA | + | 5710–5770 | 61 | AGC | -3 | 5980–6039 | 60 | AGC | -3 |
| trnF | − | 5769–5829 | 61 | GAA | -2 | 6038–6098 | 61 | GAA | -2 |
| nad5 | − | 5830–7441 | 1612 | ATT/T-- | 0 | 6099–7713 | 1615 | ATT/T-- | 0 |
| trnH | − | 7439–7499 | 61 | GTG | -3 | 7711–7772 | 62 | GTG | -3 |
| nad4 | − | 7500–8769 | 1270 | ATG/T-- | 0 | 7773–9039 | 1267 | ATG/T-- | 0 |
| nad4l | − | 8769–9041 | 273 | ATA/TAA | -1 | 9039–9311 | 273 | ATA/TAA | -1 |
| trnT | + | 9044–9104 | 61 | TGT | 2 | 9314–9374 | 61 | TGT | 2 |
| trnP | − | 9105–9164 | 60 | TGG | 0 | 9375–9434 | 60 | TGG | 0 |
| nad6 | + | 9159–9656 | 498 | ATT/TAA | -6 | 9429–9926 | 498 | ATT/TAA | -6 |
| cob | + | 9643–10749 | 1107 | ATG/TAG | -14 | 9913–11016 | 1104 | ATG/TAG | -14 |
| trnS2 | + | 10748–10813 | 66 | TGA | -2 | 11015–11080 | 66 | TGA | -2 |
| trnL1 | − | 10816–10877 | 62 | TAG | 2 | 11082–11143 | 62 | TAG | 1 |
| nad1 | − | 10905–11843 | 939 | ATT/TAA | 27 | 11171–12091 | 921 | ATA/TAG | 27 |
| rrnL | − | 11846–13053 | 1208 |  | 2 | 12112–13317 | 1206 |  | 20 |
| trnV | − | 13078–13136 | 59 | TAC | 24 | 13343–13401 | 59 | TAC | 25 |
| rrnS | − | 13133–13860 | 728 |  | -4 | 13398–14135 | 738 |  | -4 |
| CR |  | 13861–15412 | 1552 |  | 0 | 14136–15648 | 1513 |  | 0 |
| trnI |  | not detected |  |  |  | not detected |  |  |  |
| trnM |  | not detected |  |  |  | not detected |  |  |  |

### 2.5 Control region

Tandem repeats were identified by sliding a ∼75-bp query unit along each CR with edlib alignment (Šošić and Šikić, 2017); copies with ≥80% identity and degenerate copies (75–79%) were recorded, and the expected number of copies was estimated from 100 shuffled CRs. (TA)_n_ microsatellites ≥16 bp were mapped. CRs of the two species and *X. yangi* were compared for conserved non-low-complexity blocks.

### 2.6 Gene-order comparison

Gene orders were compiled for *Mengenilla moldrzyki* (NC_018545), *Dipterophagus daci* (NC_058598) and *X. yangi* (OK329871) from their GenBank annotations. Three mitogenomes without annotation, *Stylops aterrimus* Newport (OZ251264), an unidentified strepsipteran (OZ532452) and *X. peckii* (CM079275), were annotated here: PCGs by TBLASTN (genetic code 5) using strepsipteran and other insect proteins, rRNAs by BLASTN, and tRNAs by ARAGORN. tRNA positions in these three genomes are therefore provisional. For *X. vesparum*, Fig. 2 shows the assembly from public reads (SRR1784860; 14,787 bp), one of the five additional mitogenomes; the partial published record (DQ364229) was used for comparison. Orders were compared with the ancestral insect arrangement (Cameron, 2014) and changes were mapped onto the strepsipteran subtree of the mitochondrial phylogeny. For the five additional mitogenomes, protein-coding and rRNA genes were located with TBLASTN and BLASTN using the *X. oxyodontes* sequences, and tRNAs with ARAGORN (-mt; strict settings first, relaxed settings for types not found), discarding genes that overlapped others by more than 40 bp; trnI, trnM and atp8 were not assessed. This pipeline reproduced the curated gene order of *X. oxyodontes*. Gene orders of the non-strepsipteran mitogenomes of the 50-record data set were taken from their GenBank feature tables.

**Fig. 1.**
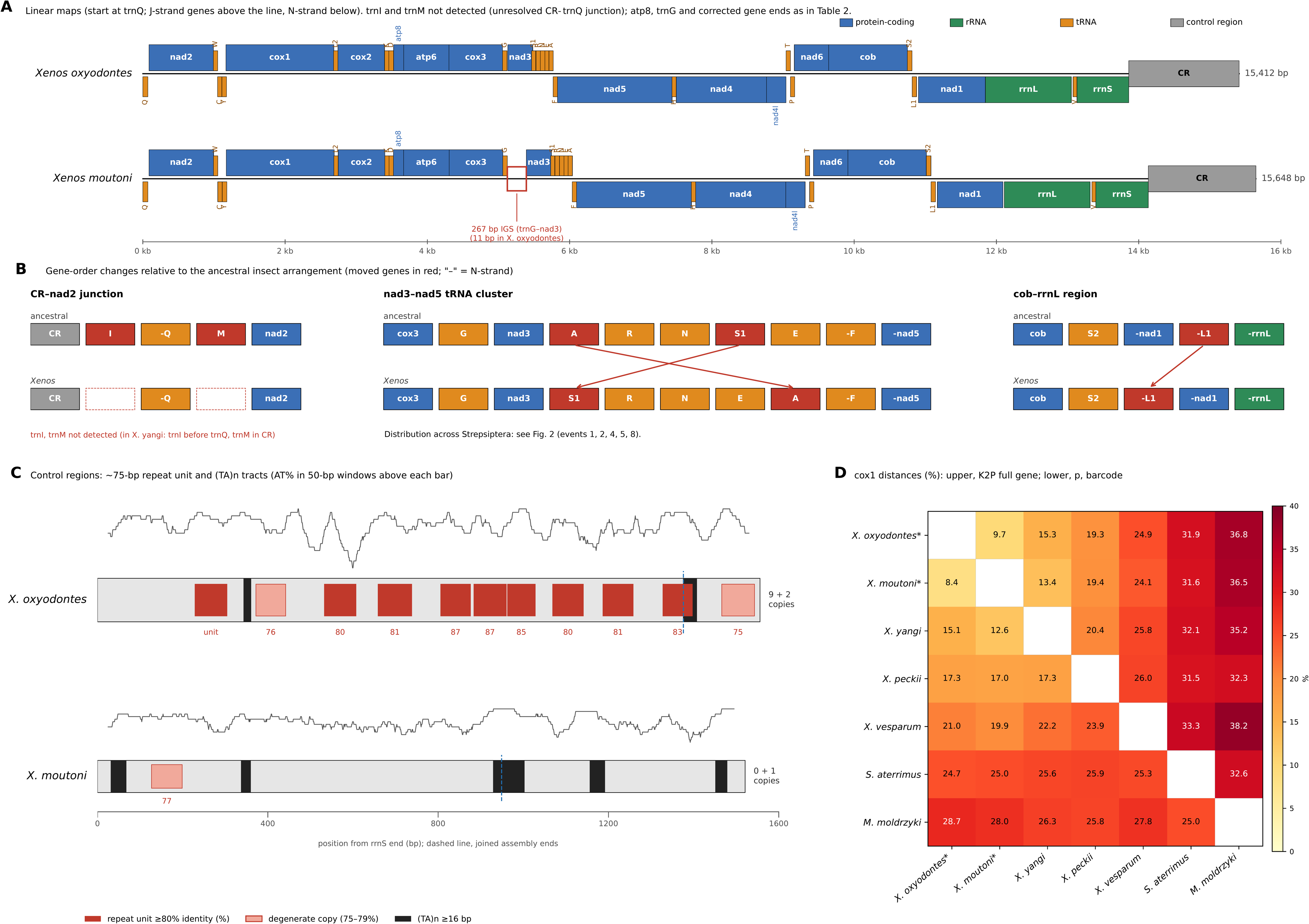
Mitochondrial genomes of *Xenos oxyodontes* and *X. moutoni*. (A) Linear maps starting at trnQ; J-strand genes above and N-strand genes below the line; protein-coding genes blue, rRNAs green, tRNAs orange (one-letter codes), control region grey. The red box marks the 267-bp trnG–nad3 spacer of *X. moutoni*. (B) Gene-order changes relative to the ancestral insect arrangement. (C) Control regions from the rrnS end towards trnQ: red boxes, copies of the ∼75-bp unit with ≥80% identity to the first copy (percent identity below); pink, degenerate copies (75–79%); black, (TA)_n_ tracts ≥16 bp; dashed line, position where the assembly ends were joined. The trace above each bar shows A+T content in 50-bp windows. Plotted sequences include the junction (TA)_n_ and are a few base pairs longer than the CR lengths in Table 2. (D) cox1 distances among Strepsiptera (%): upper triangle, K2P over the full gene; lower triangle, uncorrected p over the 658-bp barcode region; asterisks, this study. *X. yangi* is represented by OK329871, which is identical in cox1 to MW222190.

**Fig. 2.**
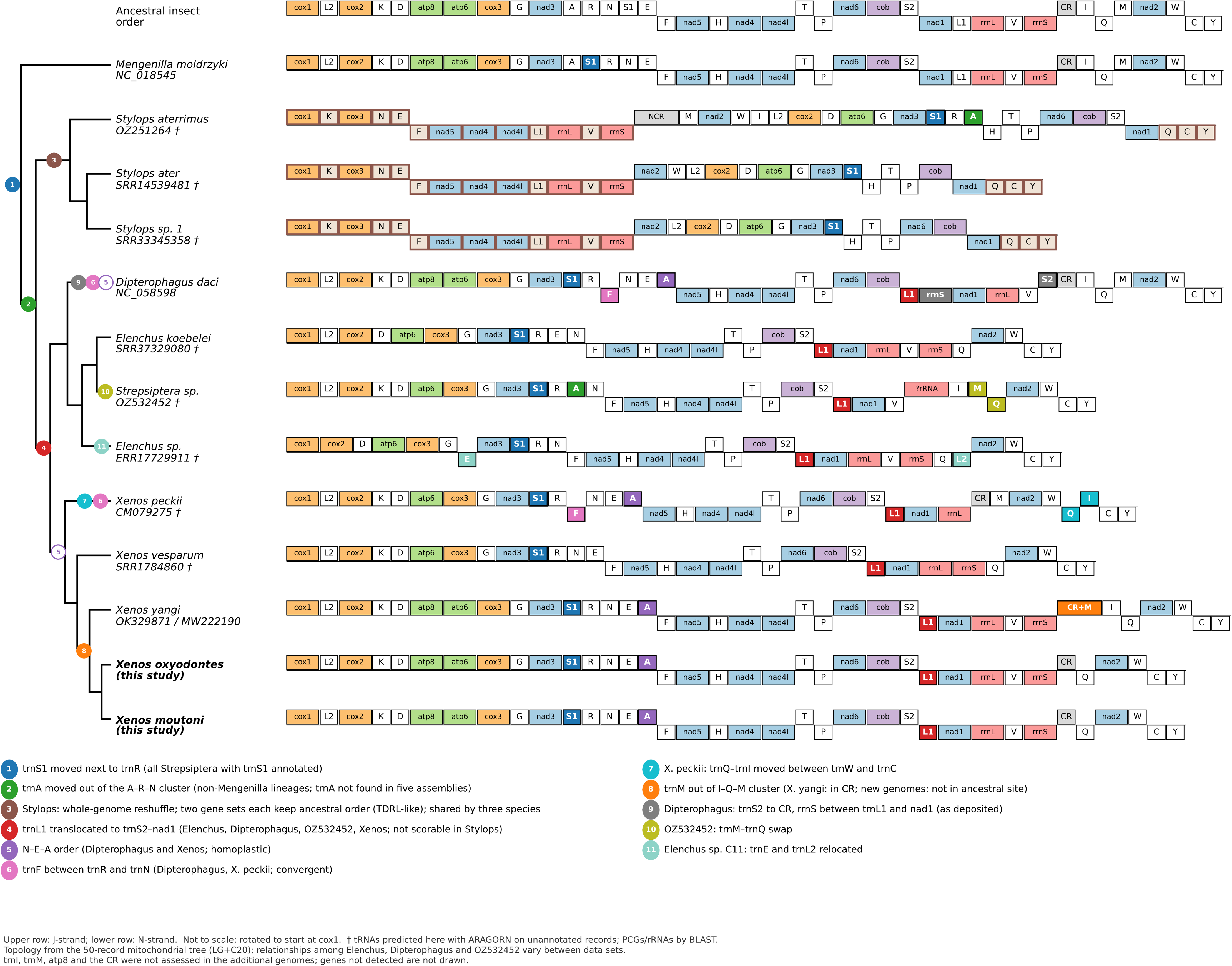
Evolution of mitochondrial gene order in Strepsiptera. Thirteen gene orders (rotated to start at cox1; upper row J-strand, lower row N-strand; not to scale) are arranged on the strepsipteran subtree of the 50-record mitochondrial phylogeny (Fig. S16). Numbered circles mark the inferred changes listed below the figure; open circles, homoplastic or reversed states. In the three *Stylops* species, genes framed in brown form the second of two interleaved sets that each retain the ancestral order (TDRL-like event 3). †, tRNAs predicted here with ARAGORN.

### 2.7 Phylogenetic analyses

#### Matched taxon set

To compare data types directly, we assembled 23 species (Table S1): six Coleoptera, five Hymenoptera, *Chrysoperla carnea* (Stephens), two Diptera, *Ctenocephalides felis* (Bouché), *Bombyx mori* Linnaeus, *Rhyacophila brunnea* Banks, two Hemiptera as outgroup, and four strepsipterans with genome assemblies (*X. yangi*, *X. peckii*, *Stylops aterrimus*, *M. moldrzyki*). The two new mitogenomes were added to the mitochondrial and rRNA analyses (25 taxa).

#### Mitochondrial data

The 12 PCGs except atp8 were extracted consistently from each mitogenome by TBLASTN (code 5), or translated from our annotation for the new species. Genes were aligned with MAFFT L-INS-i (Katoh and Standley, 2013), trimmed with trimAl automated1 (Capella-Gutiérrez et al., 2009) and concatenated (2,918 aa). Trees were inferred in IQ-TREE 2.0.7 (Minh et al., 2020a; version 3.1.4 was used for the 25-taxon nuclear analysis of Fig. S4 and for the bootstrap analysis of the 80 nuclear genes) under LG+C20+F+G (Le and Gascuel, 2008; Quang et al., 2008) and the richer LG+C60+F+G mixture, both with the PMSF approximation (Wang et al., 2018), and under a gene-partitioned model selected by ModelFinder among mitochondrial matrices (Kalyaanamoorthy et al., 2017), each with 1,000 ultrafast bootstraps (UFBoot; Hoang et al., 2018). A broader mitochondrial dataset of 44 records (43 distinct terminals, because MW222190 and *X. yangi* are identical), including 11 strepsipteran records and representatives of most holometabolous orders was analysed in the same way (3,094 aa; Fig. S3); a psocodean outgroup was removed because of its extreme branch length. For the gene-order mapping (Figs 2, 3c), these 44 records were extended to 50 with the five additional strepsipteran mitogenomes (with the earlier partial *E. koebelei* assembly) and the psocodean *Franciscoloa roseicapillae* Price & Beer, and analysed in the same way (Fig. S16). For both broader data sets, a tree with Strepsiptera sister to the 12 Coleoptera was found by a constrained search and compared with the ML tree by the AU test.

**Fig. 3.**
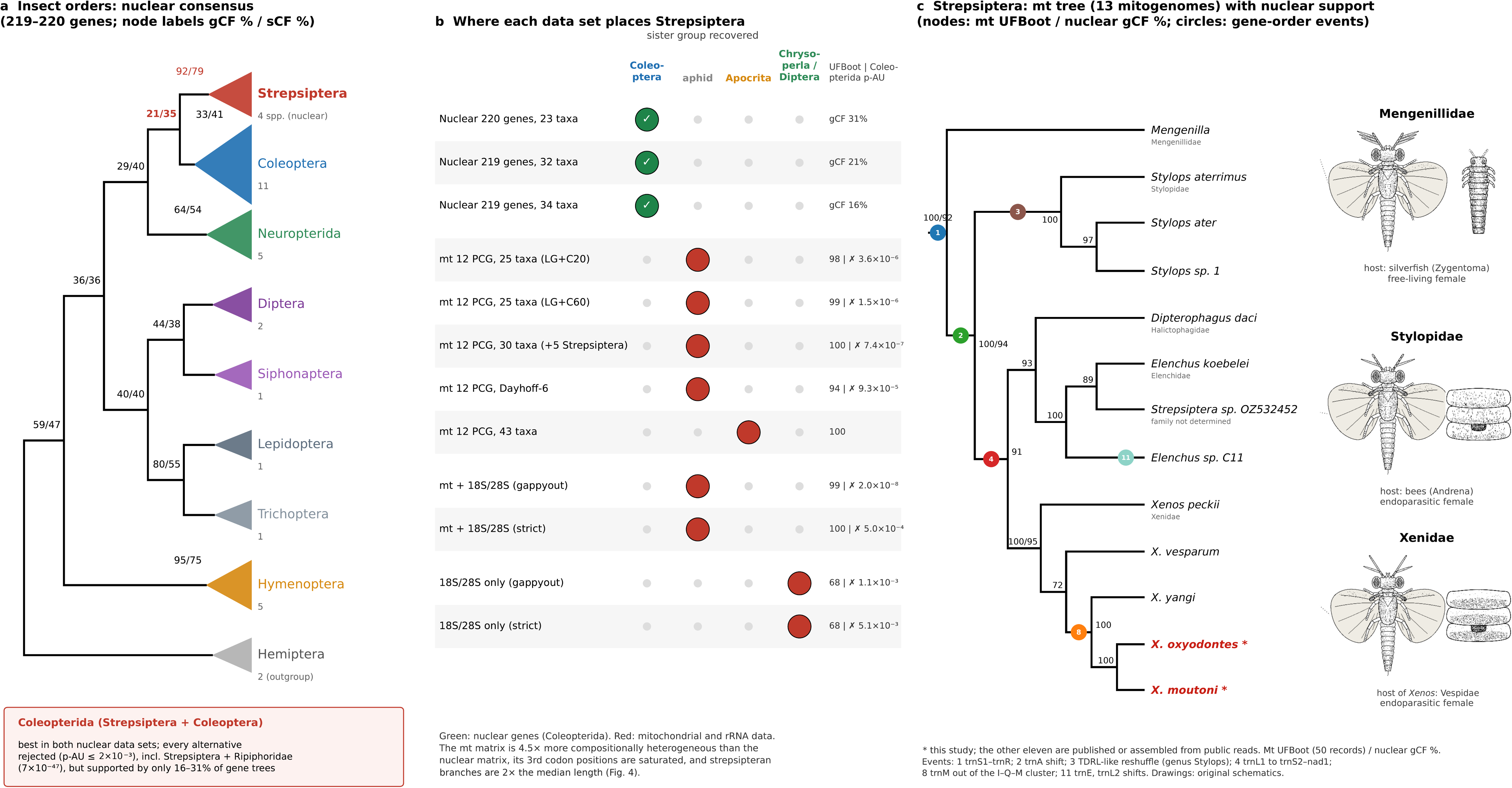
Schematic summary of phylogenetic results. (a) Order-level consensus of the nuclear analyses (32 taxa, 219 genes; topology identical with 23 taxa); clades are collapsed (triangle size reflects taxon number) and node labels give gene and site concordance factors (gCF/sCF, %). (b) Sister group of Strepsiptera recovered by each data set (including the 30-taxon mitochondrial matrix with five additional strepsipterans and the 34-taxon nuclear matrix with the two new species), with UFBoot of that placement and the AU-test p-value for the Coleopterida constraint; green, nuclear genes; red, mitochondrial and rRNA data. (c) Relationships within Strepsiptera in the mitochondrial tree of 13 mitogenomes (50-record analysis, Fig. S16); node labels give mitochondrial UFBoot, followed after a slash by the nuclear gCF of the 32-taxon analysis at the three nodes shared with it; family names are given under the terminals; numbered circles, gene-order events of Fig. 2. Right: original schematic males and females of the three families with hosts. Full trees are in Figs S1–S6 and S14–S16.

#### Nuclear rRNA

18S and 28S rRNA genes were taken from RefSeq/GenBank or extracted from genome assemblies by discontiguous MEGABLAST with *Tribolium castaneum* (Herbst) references, aligned with MAFFT L-INS-i and trimmed with trimAl gappyout (18S 1,735 + 28S 3,529 bp) or a strict, Gblocks-like setting (1,437 + 2,828 bp). A published partial 18S sequence deposited as *X. moutoni* (JN082907; see Section 3.7) was included, so the rRNA-only data set has 24 taxa. Mitochondrial + rRNA analyses used mtART+F+G4 (Abascal et al., 2007) for proteins and GTR+F+G4 for each rRNA. Because IQ-TREE 2.0.7 failed in the parsimony step of these mixed partitions, strepsipteran monophyly (UFBoot 100 in every other analysis) was enforced as a constraint.

#### Nuclear genes

Single-copy orthologs were identified by reciprocal best hits to *T. castaneum* with DIAMOND (Buchfink et al., 2021; 1,105 orthologs present in all 19 annotated proteomes). For the unannotated strepsipteran assemblies, proteins were reconstructed from TBLASTN hits chained along a contig. To test whether the *Tribolium* queries bias these reconstructions towards beetles, the proteins of *X. peckii*, *X. yangi*, *S. aterrimus* and *M. moldrzyki* were reconstructed again from the genome assemblies with honey bee queries (*Apis mellifera*, GCF_003254395.2; reciprocal best hits of the *Tribolium* proteins, found for 173 of the 220 genes) and compared with the *Tribolium*-based reconstructions by local alignment. Hits nearly identical to hymenopteran sequences (the hosts are Hymenoptera) were checked for contamination (none in *X. yangi* or *X. peckii*; one in *Stylops*). After alignment and trimming, 220 genes with high occupancy and low mean p-distance (150,119 aa) were analysed under LG+F+G4, with gene and site concordance factors (gCF/sCF; Minh et al., 2020b) from 219 gene trees. Because bootstrapping the full matrices was computationally prohibitive, support for them is given as concordance factors, and the 80 most conserved genes were re-analysed under LG+C20+F+G (PMSF; 1,000 UFBoot replicates). A 32-taxon dataset added *Priacma serrata* (LeConte) (Archostemata), *Dromius quadrimaculatus* (Linnaeus) (Adephaga), *Metoecus paradoxus* (Linnaeus) (Ripiphoridae), two Meloidae (*Mylabris quadripunctata* (Linnaeus), *Hycleus marcipoli* Pan & Bologna), and four Neuropterida (219 genes, 144,505 aa).

#### Nuclear genes of the two new species

Illumina reads of *X. oxyodontes* (Ves54377) and *X. moutoni* (Ves57876) were searched against the 220 nuclear proteins (*Tribolium*, *Mengenilla*, *Stylops*-group and *Xenos* references; 1,064 sequences) with DIAMOND BLASTX (e-value 1e-5; first 30 million read pairs per sample). Reads were assigned to the gene of their best hit (534,831 and 467,721 read pairs), assembled per gene with MEGAHIT (Li et al., 2015; minimum contig 150 bp), and proteins were reconstructed from TBLASTN hits chained along the contigs against the *X. peckii* reference. The proteins were added to the existing gene alignments with MAFFT (--add --keeplength) and the original trimming mask was applied, giving a 34-taxon matrix of 144,505 amino-acid sites in which the new species had 125,012 and 124,058 non-gap sites (*X. peckii*, 131,253). Pairwise amino-acid identity between species was calculated over the sites of this matrix that were not gaps in either species. The tree and the AU tests followed the 32-taxon analysis (LG+F+G4, fast search, constrained alternatives optimised before testing). For Fig. S4, the 34-taxon matrix was reduced to the 23 matched taxa plus the two new species (25 taxa; 144,505 sites) and analysed with LG+F+G4 in IQ-TREE; gCF/sCF were calculated with the 34-taxon gene trees pruned to these 25 taxa.

#### Topology tests

For each data set, alternative placements of Strepsiptera were optimised as constrained trees and compared with the ML tree by the approximately unbiased (AU) test (Shimodaira, 2002) with 10,000 RELL replicates.

#### Extended strepsipteran sampling

Proteins of the five additional strepsipterans (*X. vesparum*, *S. ater*, *Stylops* sp. 1, *E. koebelei*, *Elenchus* sp. C11) were found by TBLASTN (genetic code 5) with the *X. oxyodontes* proteins and added to the existing gene alignments with MAFFT --add --keeplength, retaining the same trimmed columns (30 taxa, 2,918 positions). Missing or partial genes were coded as gaps (*nad6* was not recovered by TBLASTN in four of the five). The ML tree (LG+C20+F+G, 1,000 UFBoot) and the AU tests (Coleopterida and Strepsiptera + *Chrysoperla* as constrained trees) were repeated on this matrix.

#### Parsimony analyses

The amino-acid matrices were also analysed under maximum parsimony with TNT 1.6 (Goloboff and Morales, 2023): the 25- and 30-taxon mitochondrial matrices (2,918 characters) and the 23- and 25-taxon nuclear matrices. Characters were unordered and equally weighted, gaps and ambiguous residues were treated as missing data, and trees were rooted on *Cimex lectularius*. Because the complete nuclear matrices exceeded the memory available to the program, parsimony-uninformative characters were removed from them (60,495 of 150,119 and 59,171 of 144,505 characters retained), which affects neither the topology nor differences in tree length. Searches used the new-technology algorithms (xmult: sectorial searches, 10 ratchet and 10 drifting iterations and tree fusing, at level 10) until the minimum length was found 30 times (10 times for the nuclear matrices), followed by TBR branch swapping. Group support was estimated by symmetric resampling and by jackknifing (1,000 replicates each; absolute frequencies; 10 random addition sequences with TBR per replicate, five for the nuclear matrices). To measure the cost of the alternative position of Strepsiptera, searches were repeated with Strepsiptera + Coleoptera enforced as a positive constraint (mitochondrial matrices) or as a negative constraint (nuclear matrices), and the lengths were compared with those of the unconstrained trees.

### 2.8 Compositional heterogeneity and saturation

Per-taxon χ^2^ composition tests were taken from IQ-TREE. Relative composition frequency variability (RCFV; Zhong et al., 2011) and a principal component analysis of amino-acid frequencies were computed for the mitochondrial (25 taxa) and nuclear (32 taxa) matrices; the five additional strepsipterans were added to the PCA and to the root-to-tip comparison (30 taxa; Fig. 4a, c). Root-to-tip distances were measured on the ML trees rooted on *Cimex lectularius* Linnaeus. For saturation, codon-aligned mitochondrial nucleotides (24 taxa with nucleotide data) were split by codon position; uncorrected p-distances, transitions and transversions were plotted against patristic distances from GTR+F+G4 branch lengths on the fixed C20 topology. Amino-acid saturation was assessed in the same way, by plotting uncorrected p-distances against patristic distances on the ML trees of the mitochondrial and nuclear matrices (Fig. 4f). To reduce compositional bias, the mitochondrial amino-acid matrix was recoded into six Dayhoff groups (Susko and Roger, 2007) and analysed under GTR+G (morphological data type), with an AU test of the Coleopterida constraint.

**Fig. 4.**
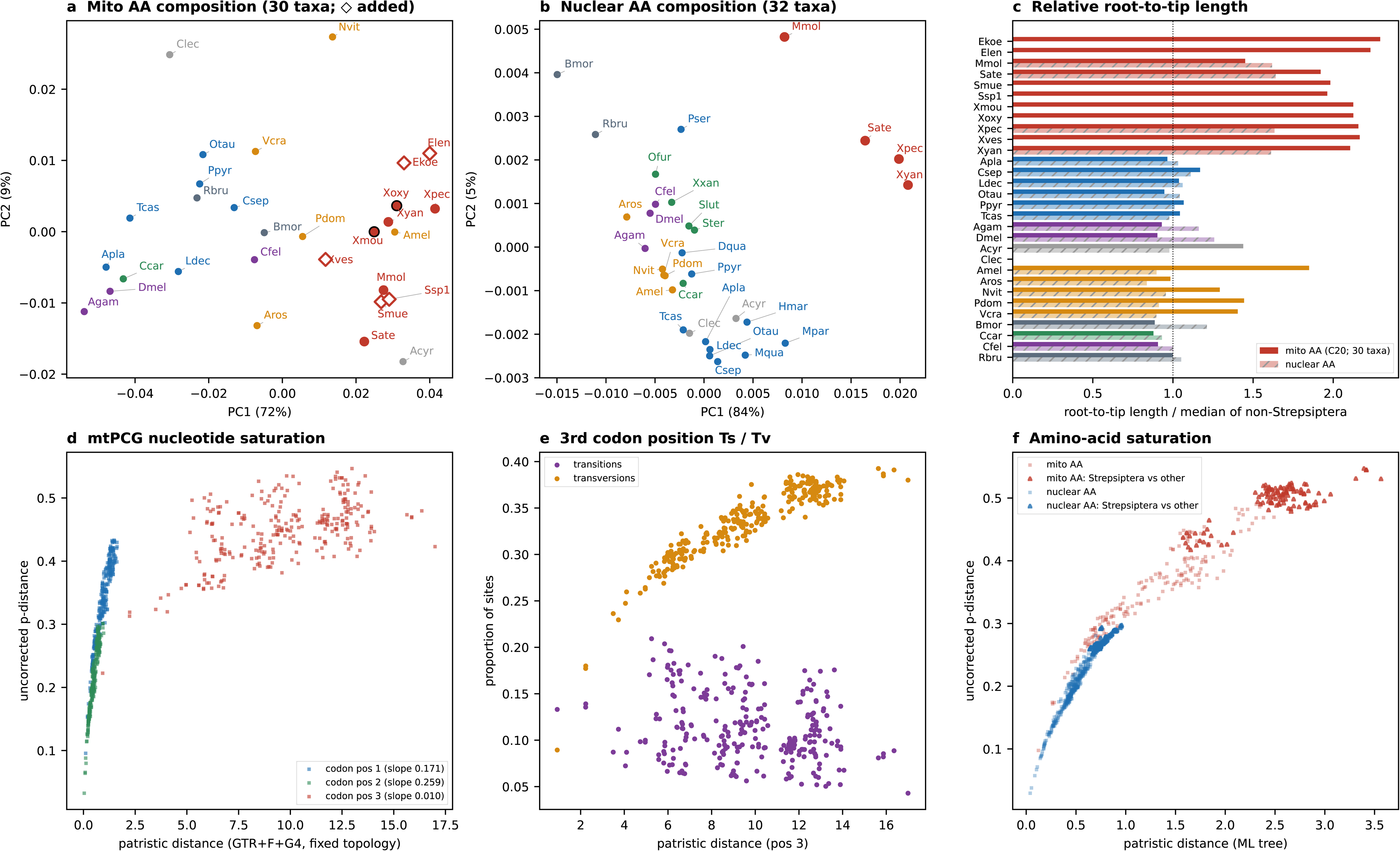
Composition, branch lengths and saturation of the mitochondrial and nuclear matrices. (a, b) Principal component analysis of amino-acid composition of the mitochondrial (30 taxa) and nuclear (32 taxa) matrices; Strepsiptera red, new species outlined, strepsipteran mitogenomes added from SRA data shown as open diamonds in (a) and as additional bars in (c). (c) Root-to-tip lengths relative to the median of non-strepsipteran taxa (mitochondrial, 30 taxa, solid; nuclear hatched). (d) Uncorrected p-distance versus patristic distance for each codon position of the mitochondrial PCGs. (e) Transitions and transversions at third positions. (f) Amino-acid saturation for mitochondrial and nuclear matrices; triangles, comparisons between Strepsiptera and other taxa. Taxon codes as in Table S1 (Acyr, *Acyrthosiphon pisum*; Amel, *Apis mellifera*); further codes: Ekoe, *Elenchus koebelei*; Elen, *Elenchus* sp.; Smue, *Stylops ater*; Ssp1, *Stylops* sp. 1; Xves, *Xenos vesparum*; Pser, *Priacma serrata*; Dqua, *Dromius quadrimaculatus*; Mpar, *Metoecus paradoxus*; Mqua, *Mylabris quadripunctata*; Hmar, *Hycleus marcipoli*; Ster, *Sisyra terminalis*; Ofur, *Osmylus fulvicephalus*; Slut, *Sialis lutaria*; Xxan, *Xanthostigma xanthostigma*.

### 2.9 cox1 distances

cox1 sequences of the two new species, *X. yangi* (OK329871 and MW222190), *X. peckii*, *X. vesparum*, *S. aterrimus* and *M. moldrzyki* were aligned with MAFFT. The *cox1* genes of the two new mitogenomes were also compared by BLASTN with all GenBank nucleotide records of *X. oxyodontes* and *X. moutoni* (62 records, December 2026). Uncorrected p- and Kimura two-parameter (K2P; Kimura, 1980) distances were computed for the full gene (1,518 bp) and for the 658-bp barcode region (Folmer et al., 1994).

### 2.10 18S rRNA length

Full-length 18S genes from genome assemblies of *X. yangi*, *X. peckii* and *S. aterrimus* were compared with 15 other insects. Each sequence was divided into blocks by conserved primer sites (5′ end, 515F, 1200F, ∼1400 and ∼1620, 3′ end) that bracket the variable regions V1–V3, V4–V5, V6, V7–V8 and V9. Insertions relative to *T. castaneum* were counted from the multiple alignment. No full-length 18S sequence is available for the two new species.

### 2.11 Illustrations and primers

Habitus illustrations (Figs 3, S2, S3, S12, S13) are original schematic drawings in a pen-and-stipple style, generated as vector graphics by scripts written with the assistance of an AI tool (see Use of generative AI). They show family-level diagnostic characters of males (antennal segmentation and flabella, tarsal segmentation and claws; Kathirithamby, 1989; Pohl et al., 2012; Benda et al., 2022) and the free-living versus endoparasitic females. They are not drawings of particular specimens. To verify the CR–trnQ junction and recover trnI/trnM, primers were designed with Primer3 (Untergasser et al., 2012). Specificity was checked against both mitogenomes (unique 3′-terminal 18-nt match with ≤3 mismatches), and (TA)_n_ and homopolymer tracts were excluded (Tables S7, S8).

## 3. Results

### 3.1 Genome organisation

The mitogenomes of *X. oxyodontes* and *X. moutoni* are 15,412 and 15,648 bp long and have identical gene orders (Fig. 1; Table 2). Each contains 13 PCGs, the two rRNA genes, 20 tRNA genes and the CR. Of these 35 genes, 21 are on the J-strand and 14 on the N-strand; the two genes not detected, trnI and trnM, lie on the J-strand in other insects. In *X. yangi*, trnI lies directly upstream of trnQ and trnM within the CR, i.e. in the part of the molecule that is unresolved in our assemblies. The ancestral trnM position between trnQ and nad2 contains only 16–17 bp in both species. Candidate trnM structures (anticodon TAT) found with relaxed ARAGORN settings in the two CRs were not homologous to each other (61% identity, equal to shuffled controls) and were rejected.

Compared with the ancestral insect arrangement, both genomes show three changes (Fig. 1B). trnL1 (TAG) is translocated from between nad1 and rrnL to between trnS2 and nad1. The tRNA cluster between nad3 and nad5 reads S1-R-N-E-A-F instead of A-R-N-S1-E-F. trnI and trnM are absent from the I-Q-M cluster. The trnA anticodon is AGC, as in *X. yangi*, and trnG of *X. moutoni* has an ACC anticodon (TCC in *X. oxyodontes*).

Intergenic spacers are short, except for a 267-bp spacer between trnG and nad3 in *X. moutoni* (11 bp in *X. oxyodontes*), 24–27 bp between nad1/trnL1 and between rrnL/trnV, and 16–17 bp between trnQ and nad2. The longest overlaps are between nad3 and trnS1 (11–17 bp) and between nad6 and cob (14 bp).

### 3.2 Protein-coding genes, composition and selection

The PCGs total 10,670 and 10,661 bp (3,533 and 3,530 codons, excluding start and stop codons). Start codons are ATT (nad2, cox1, atp8, nad5, nad6, and nad1 in *X. oxyodontes*), ATA (cox2, nad3, nad4l, and nad1 in *X. moutoni*) and ATG (atp6, cox3, nad4, cob). Most genes end with TAA; cob (both species) and nad1 (*X. moutoni*) end with TAG, and cox2 (TA-), cox3, nad4 and nad5 (T--) have incomplete stop codons completed by polyadenylation. atp8 encodes a 49-aa protein starting with ATT and overlaps atp6 by 7 bp. Its identity of 51–59% to *X. yangi* and *X. vesparum* atp8 and its Ka/Ks of 0.24 support a functional gene.

Overall A+T content is 82.2% and 82.1% (Table S2), increasing from PCGs (80.0– 80.5%) through rRNAs (83.8–84.3%) and tRNAs (84.9%) to the CR (90.1–90.2%). The whole genomes have a slightly positive AT-skew (0.06) and a negative GC-skew (−0.32 to −0.35). Third codon positions are the most A+T rich (88.6–90.2%), and their GC-skew is strongly strand-specific: −0.78 to −0.85 in J-strand genes and +0.76 to +0.82 in N-strand genes. Codon usage is dominated by A/T-ending codons (89.3–89.4% NNA/NNT). The most frequent codons are TTA (Leu), ATT (Ile), ATA (Met) and TTT (Phe), and RSCU profiles are nearly identical between the species (Fig. S10).

All PCGs have Ka/Ks well below 1 (Fig. S11; Table S3). Between the two new species, cox1 is the most constrained (Ka/Ks 0.037), followed by cox2 (0.069), nad6 (0.070) and cob (0.089); atp8 (0.242), nad4 (0.195), nad5 (0.186), nad4l (0.171) and nad2 (0.166) are the least constrained. This ranking matches that seen across insects. Synonymous distances between the two species are 0.31–0.66. In comparisons with *X. yangi* they reach up to 1.1, close to saturation, so ratios involving *X. yangi* should be interpreted cautiously.

### 3.3 tRNA genes

Eighteen of the 20 tRNAs fold into cloverleaf structures in each species (Figs S8, S9; Table S4). trnE and trnH were annotated by MITOS2 at conserved positions but no cloverleaf was recovered, suggesting reduced arms. The TΨC stem is reduced to 2 bp in trnA, trnF, trnT and trnP of both species. trnS1 has an irregular acceptor stem (4 bp) and a short DHU arm, a condition common in insect trnS1. Acceptor stems are otherwise 6–8 bp (11 bp in *X. moutoni* trnR, probably a modelling artefact), and all anticodon stems are 5 bp.

### 3.4 rRNA genes and secondary structure

rrnS is 728 and 738 bp and rrnL 1,208 and 1,206 bp long; both lie on the N-strand separated by trnV (Table 2). The insect comparative models supported 141 (*X. oxyodontes*) and 143 (*X. moutoni*) base pairs in 12S rRNA and 222 and 217 in 16S rRNA (Fig. S7). Thermodynamic folding added 66–70 and 126–127 pairs, respectively, in regions without template support; these are drawn separately and were not used for comparisons. Between the two species, template-supported 12S pairs show no compensatory base changes and five hemi-CBCs. 16S pairs show three CBCs and twelve hemi-CBCs, which confirms the comparative model for these helices. The structures are dominated by A–U and G·U pairs, in line with the high A+T content.

### 3.5 Control region

The CRs (1,552 bp in *X. oxyodontes*, 1,513 bp in *X. moutoni*; minimum lengths) are the most A+T-rich part of the genome (90%) but differ radically in structure (Fig. 1C). The CR of *X. oxyodontes* contains eleven copies of a ∼75-bp unit (nine with ≥80% identity, two degenerate at 75–79%), whereas shuffled sequences of the same composition contain essentially none. *X. moutoni* retains only a single degenerate copy (77%) and instead carries five (TA)_n_ blocks of up to 74 bp. The unit is absent from the CR of *X. yangi*, and no conserved non-low-complexity block was shared by the three CRs.

### 3.6 Gene-order evolution across Strepsiptera

Thirteen strepsipteran gene orders (six published, the two new ones and five assembled from public reads) differ by eleven inferred changes when mapped onto the phylogeny (Fig. 2). The five assembled genomes were annotated by BLAST and ARAGORN, so that some tRNAs, nad6 or atp8 are missing in individual genomes. The trnS1–trnR adjacency (event 1) is present in every strepsipteran in which trnS1 was found, including *Mengenilla* (cluster A-S1-R-N-E), both *Elenchus* species and the *X. vesparum* assembly from public reads, and is therefore a candidate synapomorphy of the order. It was absent from all 34 non-strepsipteran mitogenomes of the 50-record data set, including 12 Coleoptera and six Neuropterida; 31 of them have the order A-R-N-S1-E-F or R-A-N-S1-E-F. In all Stylopidia in which *trnA* was found, it lies downstream of S1-R (event 2). The translocation of trnL1 to between trnS2 and nad1 (event 4) is shared by both *Elenchus* species, *Dipterophagus*, the unidentified strepsipteran OZ532452 and *Xenos*, that is, by all lineages except *Mengenilla* in which it can be scored (the *Stylops* reorganisation obscures it); it is thus not restricted to *Xenos*. These lineages form a clade in the mitochondrial trees (UFBoot 84–91; Figs S14, S16). The N-E-A order occurs in *Dipterophagus* and all *Xenos* but not in OZ532452, so it is either homoplastic or was lost in OZ532452 (event 5). Within *Xenos*, trnM is in its ancestral position in *X. vesparum* and *X. peckii*, lies in the CR of *X. yangi* and was not found at its ancestral site in the two new species (event 8), a change potentially uniting the *X. yangi* + (*X. oxyodontes* + *X. moutoni*) clade. The gene order of *X. vesparum* equals that of *X. oxyodontes* except for trnA and trnV, whose positions were not resolved. Lineage-specific changes include a trnF shift in *Dipterophagus* and *X. peckii*, a trnQ–trnI shift in *X. peckii*, trnS2 and rrnS shifts in *Dipterophagus*, and derived positions of trnE and trnL2 in *Elenchus* sp. C11. The complete *E. koebelei* genome (17,471 bp) has the same order as the earlier partial sequence, with trnI and trnM next to trnQ and a non-coding region of about 3.6 kb; nad6 and atp8 were not detected.

The three *Stylops* mitogenomes are the most rearranged. Their PCGs and rRNAs fall into two interleaved sets: nad2, cox2, atp6, nad3, nad6, cob and nad1 in one, and cox1, cox3, nad5, nad4, nad4l, rrnL and rrnS in the other. Each set keeps the ancestral relative order and all genes keep their ancestral strand. This pattern is the signature of a tandem duplication followed by random loss (TDRL; Boore, 2000) of the whole coding region (event 3). *Stylops ater* and *Stylops* sp. 1 (15.7 and 15.4 kb) share the arrangement with *S. aterrimus* (24.7 kb), so the reorganisation is a change of the genus *Stylops*, whereas the about 10 kb of non-coding sequence of *S. aterrimus* is a separate, species-level feature.

### 3.7 Species identity

The two new species differ by 9.7% (K2P; 9.0% p-distance) over the full cox1 and by 8.4% in the barcode region (Fig. 1D). This is well above typical intraspecific values in insects (Hebert et al., 2003) and consistent with their sister-species relationship in all trees. Both identifications were confirmed against published sequences. The *cox1* of Ves54377 was 99.4–100% identical (BLASTN) to all 16 GenBank *cox1* sequences of *X. oxyodontes*, including those of Nakase and Kato (2013; AB759562–AB759569), and that of Ves57876 was 98.5–100% identical to 33 sequences of *X. moutoni*, including AB759570–AB759582; identities to sequences of the other species were 88.6–92.0%. Ten further *cox1* records deposited as *X. moutoni* (AB705465–AB705472, JN082805, LC890391) were 99.3–100% identical to Ves54377 and therefore belong to *X. oxyodontes*. The same holds for the *nad1* and 16S sequences from the same study as JN082805 (JN082841 and JN082872; 99.9% and 99.5%), so the partial 18S sequence JN082907 used in our rRNA analyses probably also comes from *X. oxyodontes*. Distances to *X. yangi* are 13.4–15.3%, to the other *Xenos* 19.3– 24.9%, to *Stylops* 31.6–31.9% and to *Mengenilla* 36.5–36.8% (K2P). The mitogenome deposited as *X.* cf. *moutoni* (MW222190) is identical to *X. yangi* (OK329871 = NC_067052) in all 12 concatenated proteins (0 of 3,052 sites), cox1 (0 of 1,518 bp) and both rRNAs. MW222190 predates the description of *X. yangi* (Dong et al., 2022). We therefore treat MW222190 as *X. yangi* and cite both accession numbers. It differs from our *X. moutoni* by 12.6% (barcode p-distance).

### 3.8 Position of Strepsiptera: mitochondrial versus nuclear data

Within Strepsiptera, all analyses recovered (*X. oxyodontes* + *X. moutoni*) + *X. yangi*, followed by *X. vesparum*, *X. peckii*, *Stylops* and *Mengenilla* where sampled, with maximal or high support (Fig. 3c; Figs S1–S3).

Between orders, the data sets disagreed (Fig. 3; Table 3). Mitochondrial data never recovered Coleopterida. With the matched 25-taxon sampling, mitochondrial proteins under LG+C20+F+G placed Strepsiptera as sister to the aphid *Acyrthosiphon pisum* (Harris) (Fig. 3b; Fig. S1). Coleopterida was rejected (ΔlnL 123.3, p-AU 3.6×10^−6^), as was a sister relationship with Neuroptera. The richer LG+C60+F+G mixture gave the same placement (UFBoot 99) and again rejected Coleopterida (ΔlnL 119.4, p-AU 1.5×10^−6^). The gene-partitioned model also placed Strepsiptera as sister to the aphid (UFBoot 99). With five further strepsipteran mitogenomes assembled from public data (30 taxa; Table 3; Fig. S14), Strepsiptera were monophyletic (UFBoot 100) and sister to *Acyrthosiphon* (UFBoot 100), and Coleopterida was rejected more strongly (ΔlnL 152.6, p-AU 7.4×10^−7^), as was a sister relationship with Neuroptera (p-AU 1.8×10^−48^). The placement was insensitive to the removal of fast sites: without the fastest-evolving 25% and 50% of alignment positions (2188 and 1459 of 2918 sites retained), Strepsiptera remained sister to *Acyrthosiphon* (UFBoot 99 and 97). With broader insect sampling the sister group changed, but Coleopterida was still not recovered: Strepsiptera grouped with apocritan Hymenoptera in the 43-terminal tree (Fig. S3) and in the 50-record tree (UFBoot 95; Fig. S16), and the AU test rejected Coleopterida for both data sets (ΔlnL 155.8, p-AU 6.6×10^−78^; ΔlnL 181.2, p-AU 5.9×10^−6^). Adding 18S and 28S rRNA did not help: mitochondrial + rRNA data again placed Strepsiptera with the aphid (UFBoot 99–100) and rejected Coleopterida (p-AU 2.0×10^−8^ and 5.0×10^−4^ for the two trimming schemes), and rRNA alone drew Strepsiptera towards *Chrysoperla* and Diptera (UFBoot 68; Coleopterida p-AU 1.1×10^−3^ to 5.1×10^−3^; Figs S5, S6).

**Table 3.** Placement of Strepsiptera and approximately unbiased (AU) tests (10,000 RELL replicates) for mitochondrial, rRNA and nuclear data sets with matched and extended taxon sampling. Constrained alternatives were optimised before testing.

| **Data set** | **Taxa / sites** | **ML placement of Strepsiptera** | **Coleopterida** | **Other alternatives (p-AU)** |
|---|---|---|---|---|
| Mitochondrial 12 PCGs, LG+C20+F+G | 25 / 2,918 aa | + *Acyrthosiphon* (UFBoot 98) | rejected; ΔlnL 123.3, p-AU 3.6×10<sup>−6</sup> | Str + Neuroptera 5.1×10<sup>−73</sup> |
| Mitochondrial 12 PCGs, LG+C20+F+G, extended sampling | 30 / 2,918 aa | + *Acyrthosiphon* (UFBoot 100) | rejected; ΔlnL 152.6, p-AU 7.4×10<sup>−7</sup> | Str + Neuroptera 1.8×10<sup>−48</sup> |
| Mitochondrial 12 PCGs, LG+C60+F+G | 25 / 2,918 aa | + *Acyrthosiphon* (UFBoot 99) | rejected; ΔlnL 119.4, p-AU 1.5×10<sup>−6</sup> | – |
| Mitochondrial, Dayhoff-6 recoded, GTR+G | 25 / 2,918 aa | + *Acyrthosiphon* (UFBoot 94) | rejected; ΔlnL 94.5, p-AU 9.3×10<sup>−5</sup> | – |
| Mito + 18S/28S, gappyout | 25 / 2,918 aa + 5,264 nt | + *Acyrthosiphon* (UFBoot 99) | rejected; ΔlnL 88.9, p-AU 2.0×10<sup>−8</sup> | Str + Hymenoptera 0.011 |
| Mito + 18S/28S, strict | 25 / 2,918 aa + 4,265 nt | + *Acyrthosiphon* (UFBoot 100) | rejected; ΔlnL 115.0, p-AU 5.0×10<sup>−4</sup> | Str + Hymenoptera 0.034 |
| 18S/28S only, gappyout | 24 / 5,264 nt | + *Chrysoperla*, then Diptera (UFBoot 68) | rejected; ΔlnL 40.2, p-AU 1.1×10<sup>−3</sup> | Str + Hymenoptera 1.8×10<sup>−4</sup> |
| 18S/28S only, strict | 24 / 4,265 nt | + *Chrysoperla* (UFBoot 68) | rejected; ΔlnL 21.9, p-AU 5.1×10<sup>−3</sup> | Str + Hymenoptera 2.3×10<sup>−3</sup> |
| Nuclear 220 genes, LG+F+G4 | 23 / 150,119 aa | sister to Coleoptera (gCF 31%) | best | Hymenoptera 4.6×10<sup>−5</sup>; Neuroptera 1.3×10<sup>−4</sup>; Mecopterida 2.5×10<sup>−7</sup>; Col+Neu 2.8×10<sup>−61</sup> |
| Nuclear 219 genes, LG+F+G4 | 32 / 144,505 aa | sister to Coleoptera (gCF 21%, sCF 35%) | best | + Ripiphoridae 7.0×10<sup>−47</sup>; in Polyphaga 1.0×10<sup>−3</sup> (p-SH 0.35); Neuropterida 2.1×10<sup>−5</sup>; Hymenoptera 1.7×10<sup>−4</sup>; Col+Neuropterida 5.5×10<sup>−48</sup> |
| Nuclear 219 genes, LG+F+G4, extended sampling | 34 / 144,505 aa | sister to Coleoptera (gCF 16%, sCF 34%) | best | + Ripiphoridae 5.1×10<sup>−46</sup>; in Polyphaga 4.3×10<sup>−4</sup> (p-SH 0.31); Neuropterida 3.0×10<sup>−63</sup>; Hymenoptera 1.9×10<sup>−3</sup>; Col+Neuropterida 2.5×10<sup>−7</sup> |

Within the order, the 30-taxon mitochondrial analysis gave maximal support to *Xenos* (five species, including *X. vesparum*), *Elenchus* and *Stylops*, and placed *Elenchus* as sister to *Xenos* (UFBoot 84; but see the parsimony result below), with *Stylops* and then *Mengenilla* as successive sister groups (Fig. S14). The broader analyses gave the same arrangement: *Dipterophagus*, OZ532452 and, where sampled, *Elenchus* formed the sister group of *Xenos* (UFBoot 86 with 44 records, Fig. S3; 91 with 50 records, Fig. S16), and *Stylops* was sister to these two together (UFBoot 100). In the 50-record tree, OZ532452 was nested within *Elenchus*, as sister to *E. koebelei* (UFBoot 89), which suggests that it belongs to Elenchidae. Nuclear data are available only for *Xenos*, *Stylops* and *Mengenilla*, so the position of *Elenchus*, *Dipterophagus* and OZ532452 rests on mitochondrial data alone and is not interpreted further. The branches of the five additional strepsipterans were as long as those of the others (2.0–2.3 times the median of the non-strepsipteran taxa), and their amino-acid compositions did not differ from those of other taxa (RCFV 0.003–0.005; mean of other taxa 0.0037).

Parsimony gave the same conflict between the two data types (Fig. S17). Each mitochondrial matrix yielded a single most parsimonious tree (14,565 steps with 25 taxa; 17,625 steps with 30 taxa) in which Strepsiptera were sister to *Acyrthosiphon* (symmetric resampling/jackknife frequencies 64/68 and 80/85); the shortest trees with Strepsiptera + Coleoptera were 95 and 132 steps longer. Each nuclear matrix also yielded a single tree (312,957 steps with 23 taxa; 306,494 steps with 25 taxa, informative characters only), in which Strepsiptera were sister to Coleoptera and *Chrysoperla* was sister to the two (100/100 for both nodes in both matrices); the shortest trees without Strepsiptera + Coleoptera were 193 and 199 steps longer. Within Strepsiptera, the parsimony trees agreed with the likelihood trees for the taxa with nuclear data, but in the 30-taxon mitochondrial tree *Elenchus* was sister to *Stylops* (94/94) and not to *Xenos*.

Nuclear genes gave the opposite result. Strepsiptera were the sister group of Coleoptera with every taxon sampling: 23 taxa (220 genes), 32 taxa (219 genes), 34 taxa including *X. oxyodontes* and *X. moutoni*, and the matched 23-taxon sampling plus the two new species (25 taxa, 219 genes, 144,505 aa) (Fig. 3a; Figs S2, S4, S15). The 80 most conserved genes (57,466 aa) analysed under LG+C20+F+G also placed Strepsiptera as sister to Coleoptera, with *Chrysoperla* as the sister group of the two (UFBoot 100 for both nodes). The strepsipteran proteins did not depend on the beetle queries used to reconstruct them: reconstructions made with honey bee queries were 98.0–99.0% identical to those made with *Tribolium* queries (173 genes; 64,987–96,362 aligned residues per species). The two new species were sister to each other and to *X. yangi*. Amino-acid identity between *X. oxyodontes* and *X. moutoni* was 94.2% (120,223 shared sites), compared with 94.3% between *X. peckii* and *X. yangi* (126,249 sites). AU tests rejected every alternative: Strepsiptera with Hymenoptera, Neuroptera, Neuropterida or Mecopterida, or nested in Coleoptera next to Ripiphoridae (p-AU 7.0×10^−47^). Placement inside Polyphaga was rejected by the AU test (p 0.001) but not by the SH test (p 0.35). With 34 taxa, the AU tests again rejected Ripiphoridae (p-AU 5.1×10^−46^), Neuropterida (3.0×10^−63^), Hymenoptera (1.9×10^−3^), Coleoptera + Neuropterida (2.5×10^−7^) and a position within Polyphaga (4.3×10^−4^; p-SH 0.31). Support for Coleopterida, although decisive in the concatenated analyses, came from a minority of genes: gCF was 31% with 23 taxa, 21% (sCF 35%) with 32 taxa, 22% (sCF 35%) with 25 taxa and 16% (sCF 34%) with 34 taxa. By contrast, Strepsiptera (gCF 92%) and Stylopidae + Xenidae (94%) were well supported with 32 taxa. With 34 taxa, gCF/sCF were 83%/77% for Strepsiptera, 76%/58% for Stylopidae + Xenidae, 78%/73% for *Xenos* and 60%/35% for *X. oxyodontes* + *X. moutoni*; with 25 taxa they were 85%/77% for Strepsiptera and 60%/36% for *X. oxyodontes* + *X. moutoni*. The lower concordance within Strepsiptera when the two new species are included probably reflects the incomplete protein reconstruction from their reads. Fig. 3 summarises these results: an order-level nuclear tree (Fig. 3a), the sister group recovered by each data set (Fig. 3b), and the genus-level strepsipteran tree shared by mitochondrial and nuclear analyses, with gene-order events and family-level morphology (Fig. 3c). The full trees are given in Figs S1–S6 and S14–S17.

### 3.9 Compositional heterogeneity, branch lengths and saturation

The mitochondrial amino-acid matrix was compositionally heterogeneous (Fig. 4; Table S6). Its RCFV (0.104) was 4.5 times that of the nuclear matrix (0.023). The χ² test rejected compositional homogeneity for 15 of 25 taxa in the mitochondrial matrix and for 24 of 32 taxa in the nuclear matrix, whose much larger number of sites makes the test more sensitive. Per-taxon RCFV values of Strepsiptera (0.0043–0.0073) overlapped those of the other taxa (0.0017–0.0065) in the mitochondrial matrix and were the highest of all taxa in the nuclear matrix (0.0011–0.0021; other taxa 0.0002–0.0015; Table S6). In the PCA of amino-acid composition, Strepsiptera lay next to *Apis mellifera* and, along PC1, *Acyrthosiphon pisum*, taxa they joined in mitochondrial trees; in the nuclear PCA they were separated from all other orders. Strepsipteran root-to-tip distances were 2.0 times the median of other taxa in the mitochondrial tree and 1.6 times in the nuclear tree. Third codon positions were saturated: their p-distance hardly increased with patristic distance (slope 0.010, R² 0.31), compared with 0.17–0.26 (R² 0.90–0.91) for first and second positions. Transitions did not increase with distance, and transversions levelled off at about 0.38. Amino-acid p-distances between Strepsiptera and other taxa reached about 0.5 in the mitochondrial matrix and increased only slowly at patristic distances above 2, whereas they stayed at about 0.3 or less in the nuclear matrix (Fig. 4f). Recoding amino acids into six Dayhoff groups did not remove the artefact: Strepsiptera remained sister to the aphid (UFBoot 94) and Coleopterida was still rejected (ΔlnL 94.5, p-AU 9.3×10^−5^).

### 3.10 18S rRNA length

Complete 18S genes from genome assemblies are 3,438 bp (*X. yangi*), 3,302 bp (*X. peckii*) and 3,164 bp (*S. aterrimus*), compared with 1,883–2,487 bp in 15 other insects (Fig. S12; Table S5). The extra length is confined to V1–V3 (+250 to +440 bp relative to *Tribolium*), V4–V5 (+500 to +590 bp) and V7–V8 (+440 to +480 bp); V6 and V9 have the usual insect length. The insertions lie at the same alignment positions in all three genera, at sites that are also variable but much shorter in other insects (largest in *Acyrthosiphon* and *Chrysoperla*).

## 4. Discussion

### 4.1 Why mitogenomes misplace Strepsiptera

Our matched comparison reproduces, with new data, the conflict that defined the Strepsiptera problem (Whiting et al., 1997; Huelsenbeck, 1998). The same taxa analysed with nuclear genes recover Coleopterida, in agreement with Niehuis et al. (2012), Boussau et al. (2014) and Misof et al. (2014), whereas mitochondrial proteins and rDNA place Strepsiptera with other long-branched or compositionally similar taxa: the aphid, apocritan Hymenoptera, or Diptera and *Chrysoperla*. Several lines of evidence indicate systematic error rather than conflicting history. Strepsipteran branches are about twice the median length. The mitochondrial matrix is compositionally heterogeneous, and Strepsiptera share their composition with the taxa they attach to. Third codon positions are saturated. The artefact also persists under site-heterogeneous mixture models (C20 and C60) and after Dayhoff recoding, which is designed to reduce compositional attraction. Composition alone does not explain the conflict, because Strepsiptera are also compositionally distinct in the nuclear matrix; long branches, saturation and the small number of mitochondrial sites probably act together. The strength of the rejections (p-AU down to 10^−8^) shows that statistical tests on mitochondrial data can be confidently wrong. Mitogenomes can therefore support relationships within Strepsiptera but should not be used to place the order.

Coleopterida itself is not a new result, and the low gene concordance we observe (16– 31%) agrees with earlier reports that its support is sensitive to analytical choices (Boussau et al., 2014). Even with Ripiphoridae and Meloidae, the beetle families with hypermetamorphic, parasitoid larvae, and with Archostemata and Neuropterida added, Strepsiptera remained sister to all Coleoptera rather than nested within them.

### 4.2 Gene order and control regions as characters within Strepsiptera

Placing gene orders on the phylogeny turns isolated observations into hypotheses of homology. The trnS1–trnR adjacency is present in both suborders and is a candidate synapomorphy of Strepsiptera. The trnL1 translocation marks all lineages except *Mengenilla* in which it can be scored, whereas the N-E-A order marks *Dipterophagus* and *Xenos* only. Event 8 (trnM leaving the I-Q-M cluster) may diagnose the *X. yangi* group, but this needs confirmation once the junction is sequenced. The TDRL-like reorganisation of *Stylops aterrimus*, together with its 24.7-kb size and ∼10 kb of non-coding sequence, shows that strepsipteran mitogenomes can change radically. Because *S. ater* and *Stylops* sp. 1 have normal genome sizes (15.4–15.7 kb) and the same arrangement, the reorganisation is shared by the genus, and the size of *S. aterrimus* reflects additional non-coding sequence. Because tRNA positions in the three unannotated genomes rest on our ARAGORN predictions, these events should be confirmed by targeted annotation. The striking CR difference between the sister species *X. oxyodontes* and *X. moutoni* suggests rapid turnover of tandem repeats, as in many insects. CR repeats may be useful population markers, but their copy number in the assembled sequences should be confirmed by long-range PCR because repeats and (TA)_n_ tracts are easily collapsed during assembly.

### 4.3 Species limits and mitogenome features of Xenos

The mitogenomes support the separation of *X. oxyodontes* and *X. moutoni* by Nakase and Kato (2013). The two species differ by 9.7% in cox1 (K2P), well above typical intraspecific values in insects (Hebert et al., 2003), and are sister species in all trees, including the nuclear tree built from genes recovered from sequencing reads (about 125,000 aligned amino-acid sites per species), where their amino-acid identity (94.2%) is similar to that between *X. peckii* and *X. yangi* (94.3%). They also differ radically in their control regions, and their hosts (*V. analis* and *V. crabro*) are consistent with the host associations reported for each species. The identity of MW222190 with *X. yangi* shows that some strepsipteran sequences in public databases carry provisional names, which should be checked before such sequences are used as references.

The two new mitogenomes conform to the general insect plan but share the derived features reported for *X. vesparum* (Carapelli et al., 2006) and *X. yangi* (Dong et al., 2022): extreme A+T bias, strong strand asymmetry at third codon positions, short and partly reduced tRNAs, and rearranged tRNA genes. Several apparent peculiarities of the automatic annotation, such as missing atp8 and trnG and overlaps of 22–41 bp, disappeared after comparison with congeners. These are common pitfalls in A+T-rich insect mitogenomes, and we recommend that annotations of strepsipteran mitogenomes be checked against close relatives. The absence of trnI and trnM is best explained by the unresolved CR–trnQ junction: both genes lie in that region in *X. yangi*, and the primers in Table S7 are designed to recover it. The CR–trnQ junction, the CR length and the presence of *trnI* and *trnM* therefore remain to be confirmed by long-range PCR with these primers.

### 4.4 Strepsipteran 18S rRNA

The 3.2–3.4-kb 18S genes recovered from recent assemblies confirm that strepsipteran 18S is among the longest in insects (cf. 2,864 nt in *Caenocholax fenyesi* Pierce; Gillespie et al., 2005). The expansions are restricted to V1–V3, V4–V5 and V7–V8 and occupy homologous positions in *Xenos* and *Stylops*, so they predate the split of Xenidae and Stylopidae. Because these regions are hard to align, their length alone contributes little phylogenetic information. Their trimmed alignment, however, still pulled Strepsiptera towards other long-branched taxa in our rRNA trees.

## 5. Conclusions

With identical taxon sampling, mitochondrial proteins and rRNA consistently and significantly misplace Strepsiptera, whereas nuclear genes recover Coleopterida. Compositional heterogeneity, saturation and long branches are consistent with systematic error, and neither site-heterogeneous mixture models nor recoding overcome it. For the strepsipteran taxa sampled for both, mitochondrial and nuclear trees agree, and mapped gene orders provide candidate synapomorphies at several levels, together with an exceptional TDRL-like reorganisation in *Stylops*. The mitogenomes of *X. oxyodontes* and *X. moutoni* share the derived *Xenos* gene order, differ strikingly in their control regions and are consistent with the two hornet parasites being distinct species; nuclear genes recovered from their sequencing reads confirm both their sister relationship and the Coleopterida result. We recommend strepsipteran mitogenomes for species-level and intra-ordinal questions, and nuclear data for placing the order.

## Data availability

The annotated mitochondrial genomes have been submitted to GenBank (accession numbers QB503846 (*X. oxyodontes*), QB503845 (*X. moutoni*)) and the raw sequencing reads to the NCBI Sequence Read Archive (*X. oxyodontes*: BioProject PRJNA1573572, BioSample SAMN65958734, SRA SRR42172601; *X. moutoni*: BioProject PRJNA1573317, BioSample SAMN65952692, SRA SRR42165594). Alignments, tree files, feature tables and analysis scripts are deposited in Zenodo (https://doi.org/10.5281/zenodo.25196635); access is restricted during peer review, an access link is provided to the editors, and the files will be made public on acceptance. The public reads used for the additional mitogenomes are listed in Section 2.1 (SRR1784860, SRR14539481, SRR33345358, SRR37329080, ERR17729911); the five additional mitogenomes, the reassembled *Elenchus koebelei* genome and the 30-, 34- and 50-taxon alignments and trees are included in the Zenodo deposit, and the five mitogenomes assembled from public reads will be submitted to GenBank as third-party annotation (TPA) records after acceptance.

## Acknowledgements and funding

This work was supported by grants from the National Research Foundation of Korea (NRF) funded by the Korean government (MSIT) (RS-2025-00561309) to U.W.H., and by the Basic Science Research Program through the NRF funded by the Ministry of Education (RS-2024-00461502) to B.P. We thank the researchers and consortia who generated the publicly available genome assemblies and sequencing reads used in this study (accessions in Section 2.1 and Table S1).

## Use of generative AI

During the preparation of this work the authors used Claude (Anthropic) to assist with bioinformatic scripting, figure preparation (including the code that generates the schematic habitus illustrations) and drafting of the text. After using this tool, the authors reviewed and edited the content as needed and take full responsibility for the content of the publication.

## Author contributions (CRediT)

**Bia Park:** Investigation, Data curation, Formal analysis, Visualization, Writing – original draft, Funding acquisition. **Moon Bo Choi:** Resources (specimen collection and identification). **Ui Wook Hwang:** Conceptualization, Methodology, Supervision, Writing – original draft, Writing – review & editing, Funding acquisition.

## Conflict of interest

The authors declare that they have no known competing financial interests or personal relationships that could have appeared to influence the work reported in this paper.

## Supplementary material legends

Fig. S1. Mitochondrial phylogeny with matched taxon sampling (25 taxa).

Fig. S2. Nuclear phylogenomic tree (32 taxa; 219 genes) with gene and site concordance factors.

Fig. S3. Broader mitochondrial phylogeny (43 terminals).

Fig. S4. Nuclear phylogeny with matched sampling and the two new species (25 taxa).

Fig. S5. Combined mitochondrial protein and nuclear 18S/28S rRNA phylogeny.

Fig. S6. Nuclear 18S/28S rRNA-only phylogeny.

Fig. S7. Secondary structures of the 12S and 16S rRNAs of *X. oxyodontes* (A, B) and *X. moutoni* (C, D).

Fig. S8. Cloverleaf structures of the tRNAs of *X. oxyodontes*.

Fig. S9. Cloverleaf structures of the tRNAs of *X. moutoni*.

Fig. S10. Relative synonymous codon usage of the 13 protein-coding genes.

Fig. S11. Nonsynonymous/synonymous substitution ratios per gene.

Fig. S12. Length of strepsipteran 18S rRNA and inserted nucleotides by variable region.

Fig. S13. Schematic illustrations of strepsipteran males and females by family.

Fig. S14. Mitochondrial phylogeny with five additional strepsipteran mitogenomes (30 taxa).

Fig. S15. Nuclear phylogeny including the two new species (34 taxa).

Fig. S16. Broader mitochondrial phylogeny used for Figs 2 and 3c (50 records).

Fig. S17. Most parsimonious trees of the mitochondrial and nuclear amino-acid matrices (TNT), with symmetric resampling and jackknife frequencies.

Table S1. Taxa and data sources.

Table S2. Base composition and skews by region, codon position and gene.

Table S3. Nonsynonymous (Ka) and synonymous (Ks) distances.

Table S4. tRNA secondary-structure features.

Table S5. Length of 18S rRNA blocks delimited by conserved primer sites.

Table S6. Per-taxon composition, composition tests and relative root-to-tip lengths.

Table S7. Primers for verifying the control region–trnQ junction and recovering trnI/trnM.

Table S8. Primer pairs and expected product sizes.

## Notes

### Competing Interest Statement

The authors have declared no competing interest.

