## Supplementary Figs and Tables for "Mitochondrial genomes place Strepsiptera with an aphid while nuclear genes place them with beetles: two new *Xenos* mitogenomes and a test of the conflict"

### Supplementary material

Supplementary figures S1–S17 and tables S1–S8 for: Mitochondrial genomes place Strepsiptera with an aphid while nuclear genes place them with beetles: two new *Xenos* mitogenomes and a test of the conflict

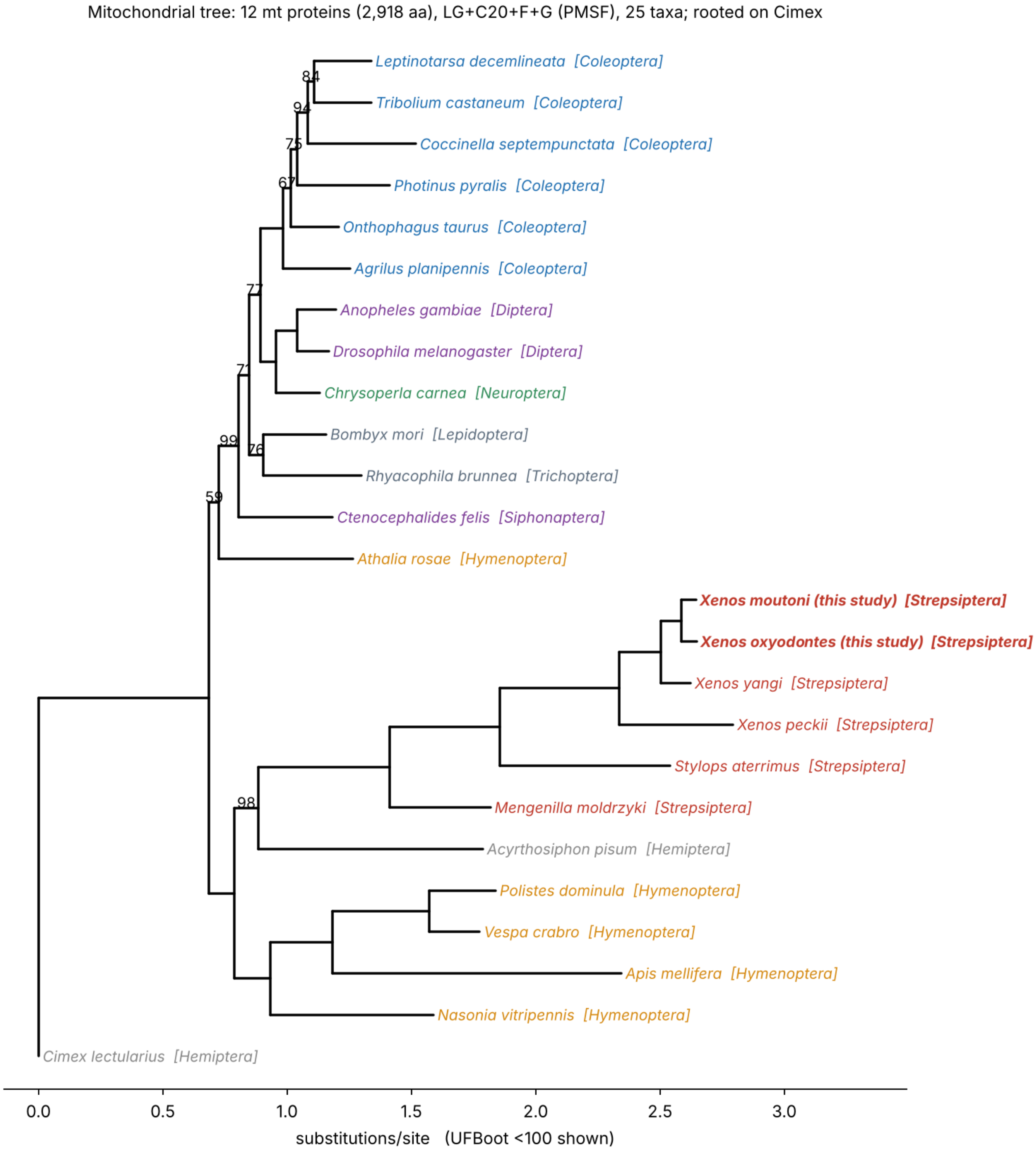


**Figure S1.** Mitochondrial phylogeny with matched taxon sampling (25 taxa; 12 PCGs, 2,918 aa; LG+C20+F+G, PMSF). Node labels are UFBoot values. Strepsiptera are recovered as sister to the aphid *Acyrthosiphon pisum* (UFBoot 98); Coleopterida is rejected (Table 3).

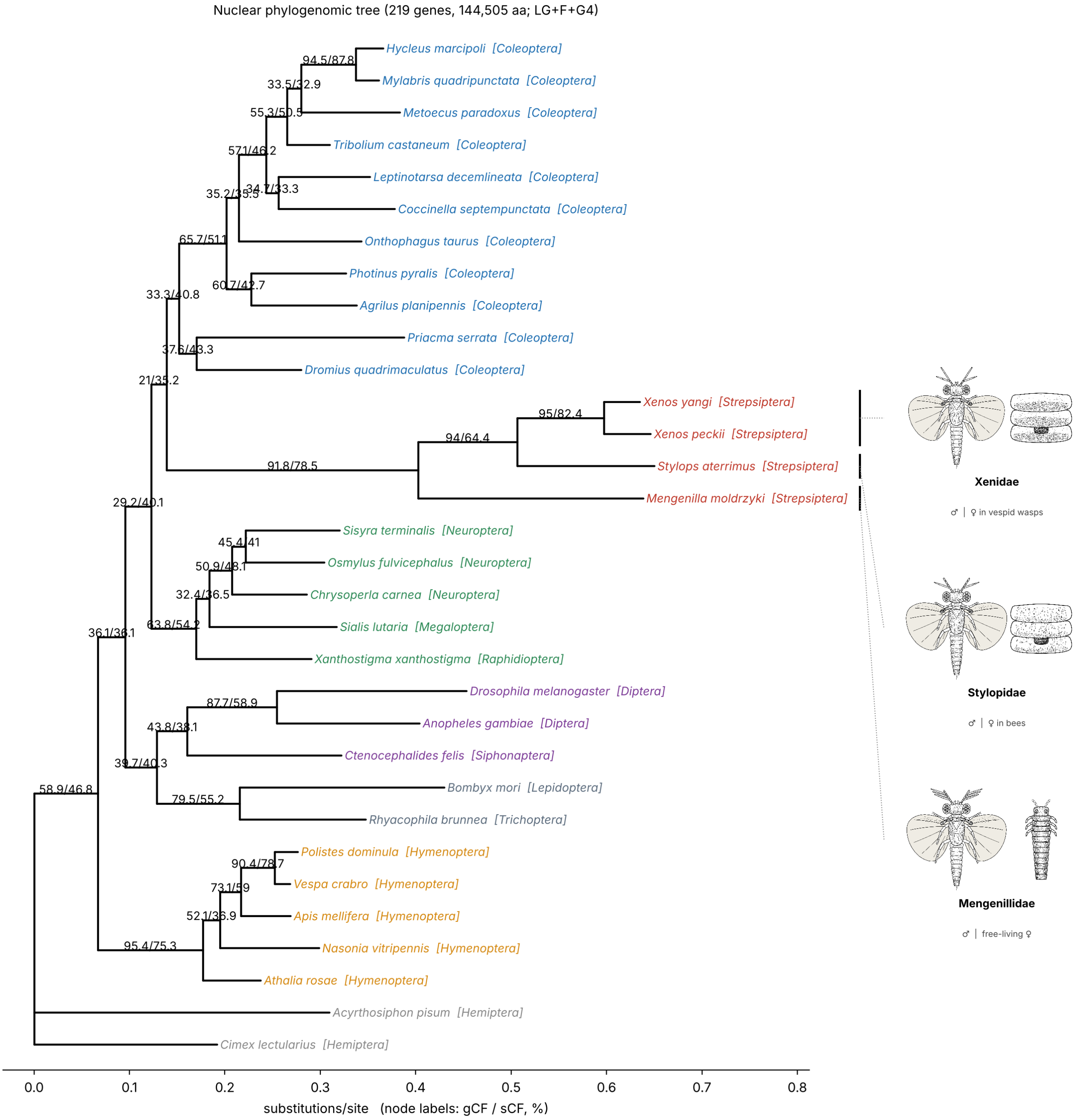



**Figure S2.** Nuclear phylogenomic tree (32 taxa; 219 genes, 144,505 aa; LG+F+G4). Node labels are gene/site concordance factors (gCF/sCF, %). Right: schematic males and females by strepsipteran family.

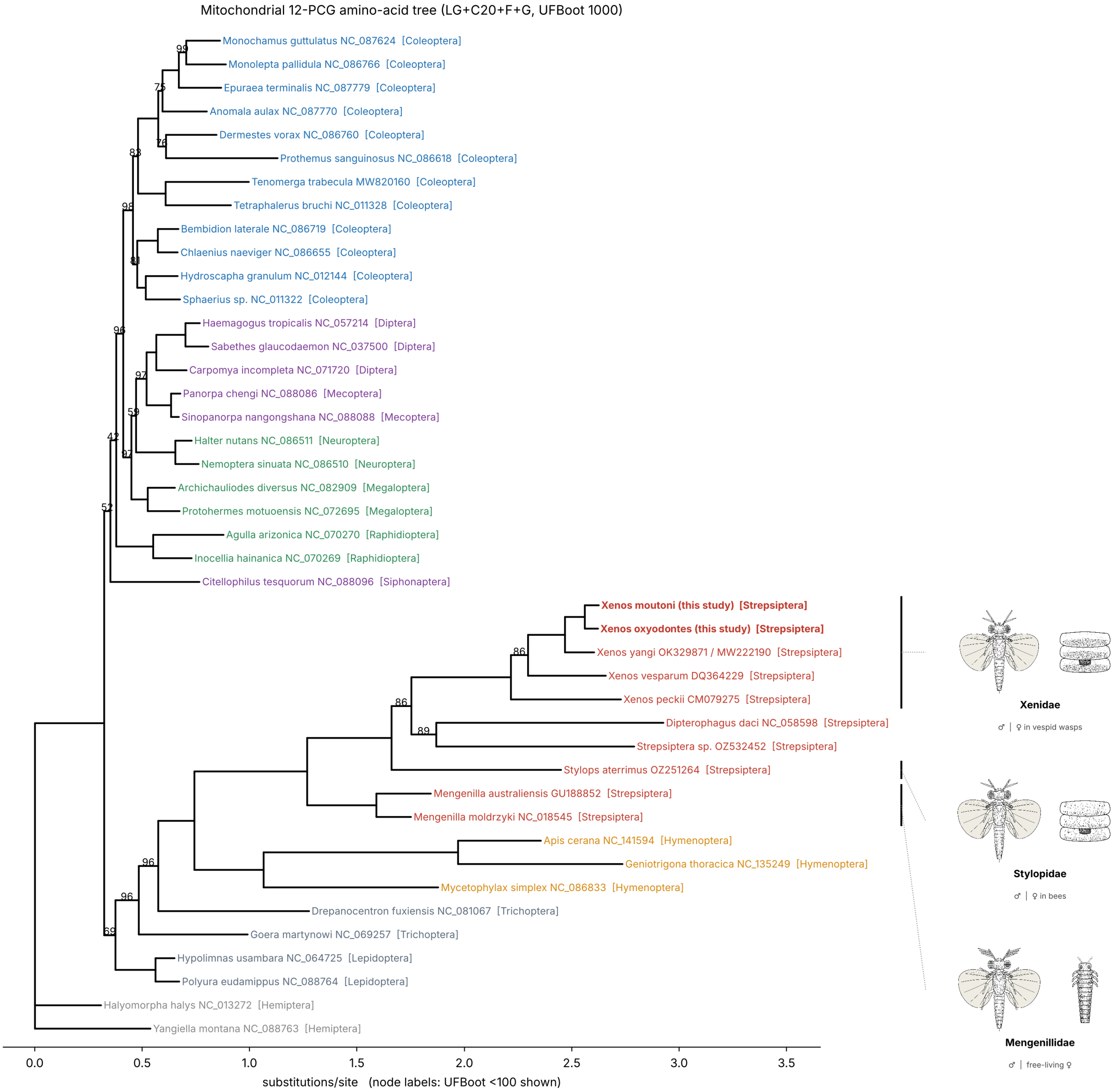



**Figure S3.** Broader mitochondrial phylogeny (43 terminals including 11 strepsipteran mitogenomes; 12 PCGs, 3,094 aa; LG+C20+F+G). UFBoot values below 100 are shown. *X. yangi* is represented by the identical records OK329871 and MW222190 (deposited as *X.* cf. *moutoni*).

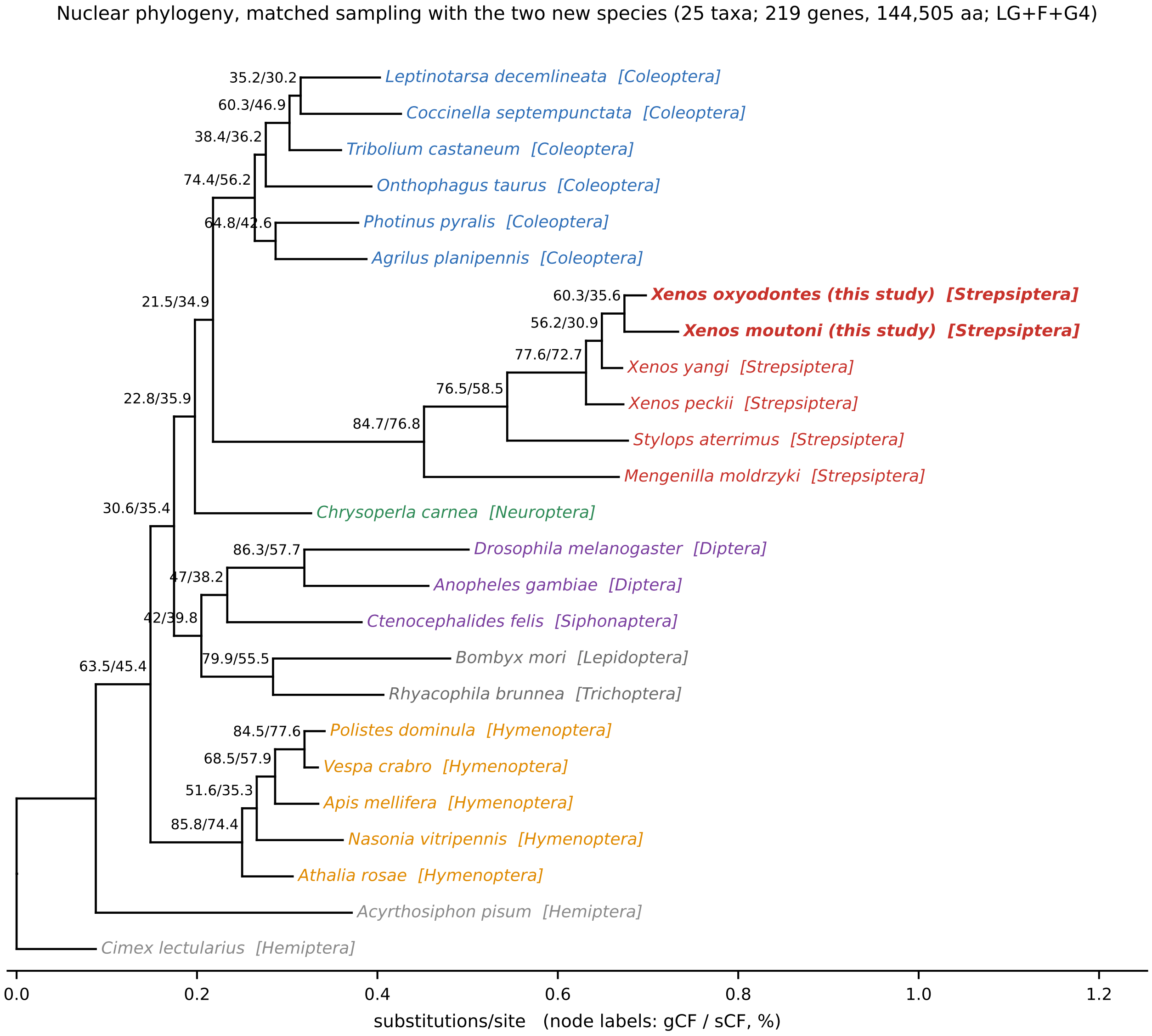


**Figure S4.** Nuclear phylogeny with matched sampling and the two new species (25 taxa: the 23 matched taxa plus *Xenos oxyodontes* and *X. moutoni*; 219 genes, 144,505 aa; LG+F+G4), rooted with Hemiptera. Node labels give gene and site concordance factors (gCF/sCF, %), computed from the 34-taxon gene trees pruned to these 25 taxa.

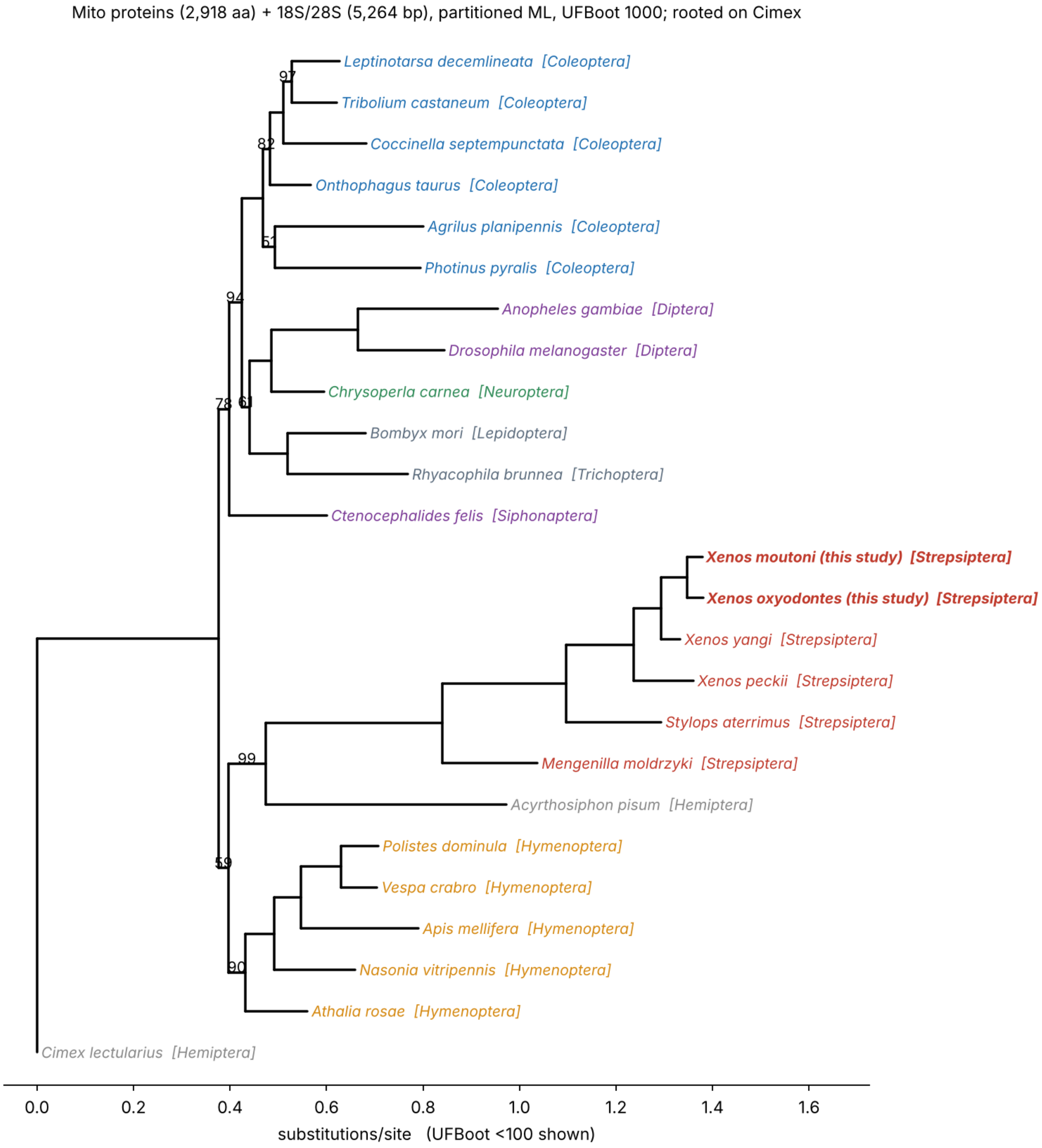



**Figure S5.** Combined mitochondrial protein + nuclear 18S/28S rRNA phylogeny (trimAl gappyout; partitioned; UFBoot).

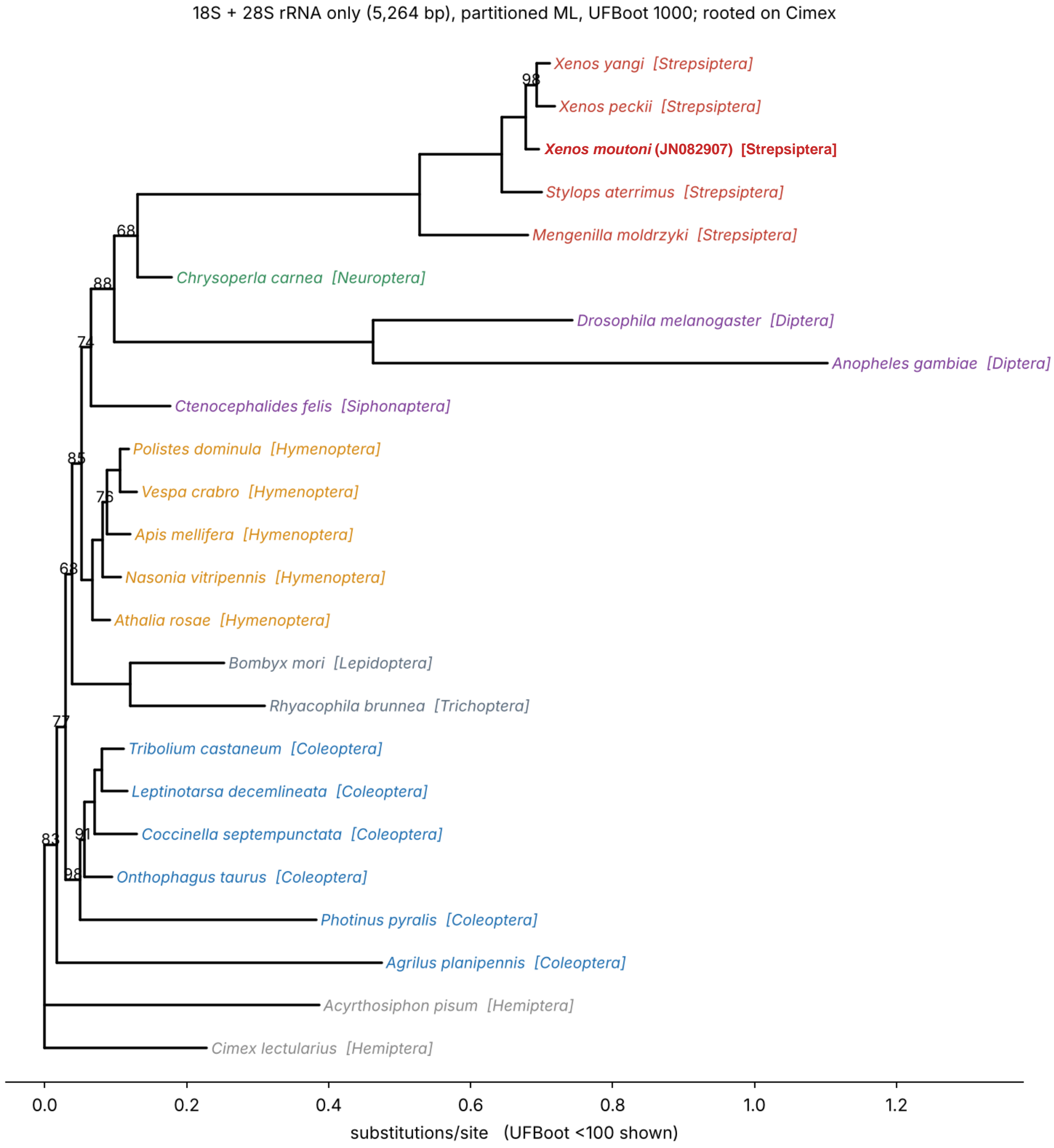


**Figure S6.** Nuclear 18S/28S rRNA-only phylogeny (24 taxa; gappyout; GTR+F+G4 per gene; UFBoot). The 18S of *Xenos moutoni* is a partial sequence deposited under that name (JN082907; Section 3.7); no 28S.

*Xenos oxyodontes mitochondrial 12S rRNA*

728 nt, 141 template base pairs (≥2 insect CRW models; dark lines) + 66 thermodynamic fill-in pairs (grey dashed). Colours vs X. moutoni: CBC (0), hemi-CBC (5), pair not canonical in other species (4), substitution, indel

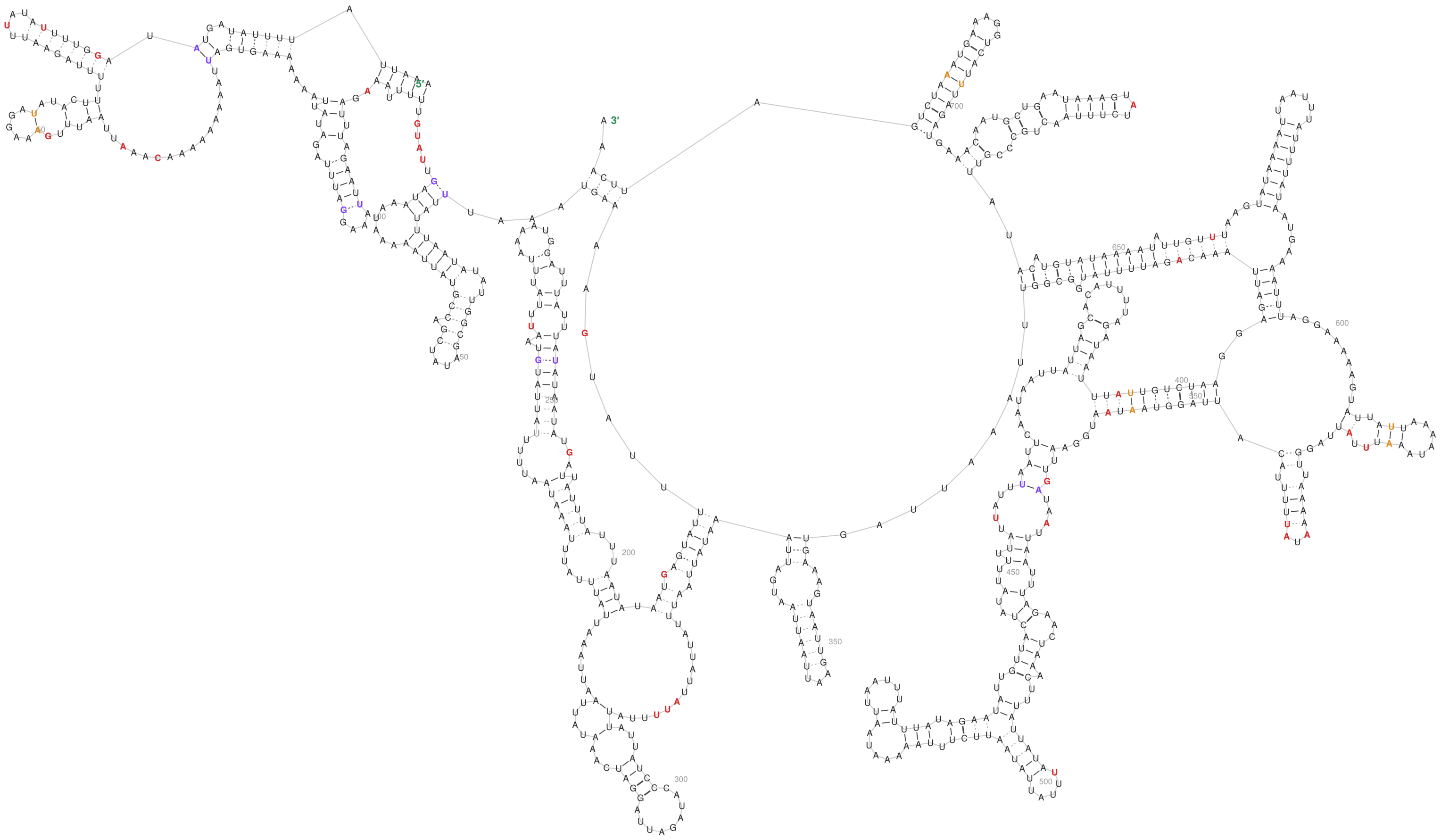


Dark lines = template-supported pairs (thick = G–C, dashed = G–U); light grey dashed = MFE fill-in, not template-supported. Colours apply to template pairs. Layout: ViennaRNA RNApuzzler.

**Figure S7A.** Secondary structure of the 12S rRNA of *X. oxyodontes*. Dark lines, base pairs supported by at least two insect comparative (CRW) models; grey dashed, thermodynamic fill-in pairs without template support. Colours compare template pairs with *X. moutoni*: blue, compensatory base change (CBC); purple, hemi-CBC; orange, pair non-canonical in the other species; red, substitution; grey, indel.

*Xenos oxyodontes mitochondrial 16S rRNA*

1208 nt, 222 template base pairs (≥2 insect CRW models; dark lines) + 127 thermodynamic fill-in pairs (grey dashed). Colours vs X. moutoni: CBC (3), hemi-CBC (12), pair not canonical in other species (12), substitution, indel

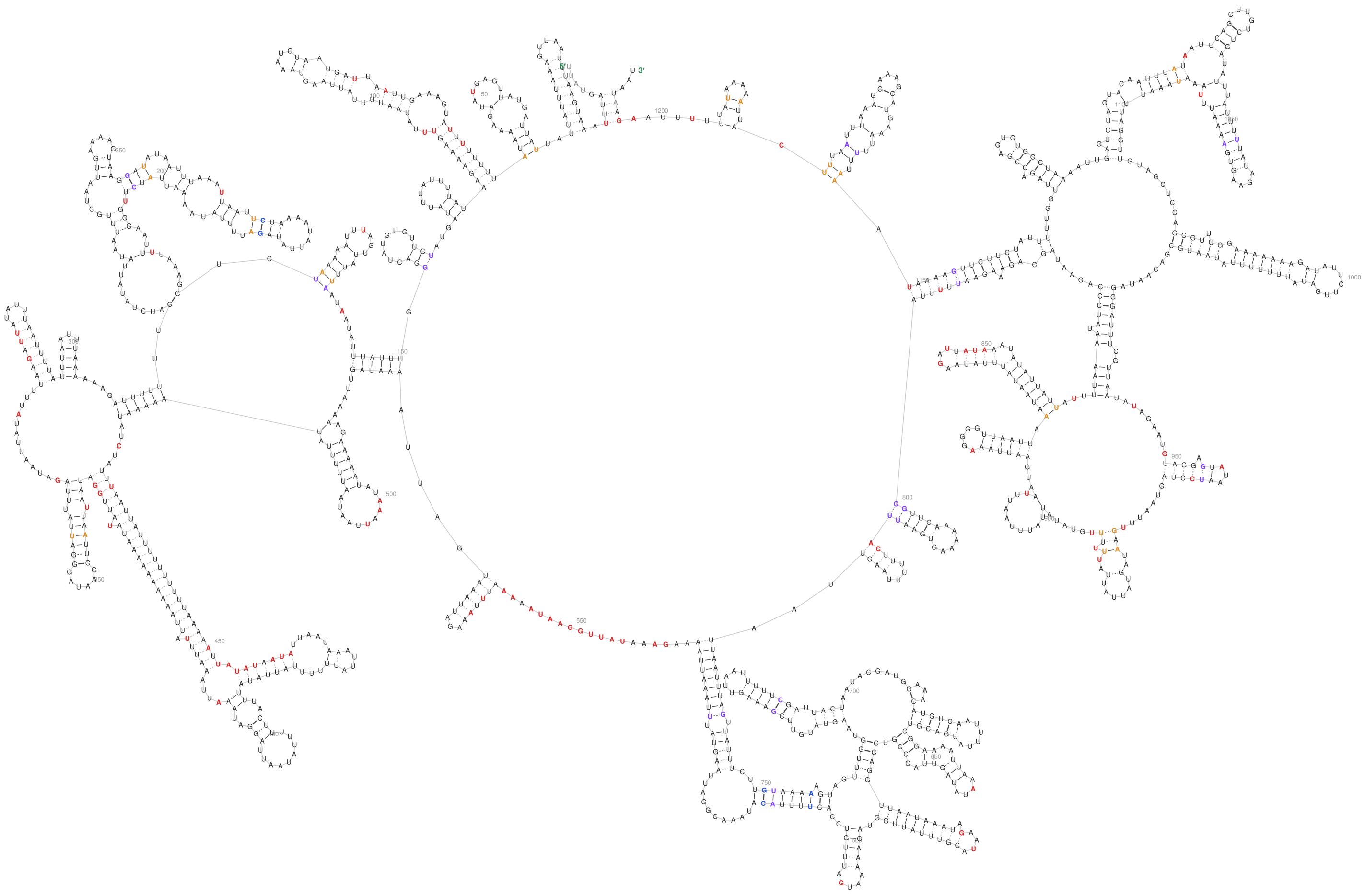


Dark lines = template-supported pairs (thick = G–C, dashed = G–U); light grey dashed = MFE fill-in, not template-supported. Colours apply to template pairs. Layout: ViennaRNA RNApuzzler.

**Figure S7B.** Secondary structure of the 16S rRNA of *X. oxyodontes*; conventions as in Fig. S7A.

*Xenos moutoni mitochondrial 12S rRNA*

738 nt, 143 template base pairs (≥2 insect CRW models; dark lines) + 70 thermodynamic fill-in pairs (grey dashed). Colours vs X. oxyodontes: CBC (0), hemi-CBC (5), pair not canonical in other species (4), substitution, indel

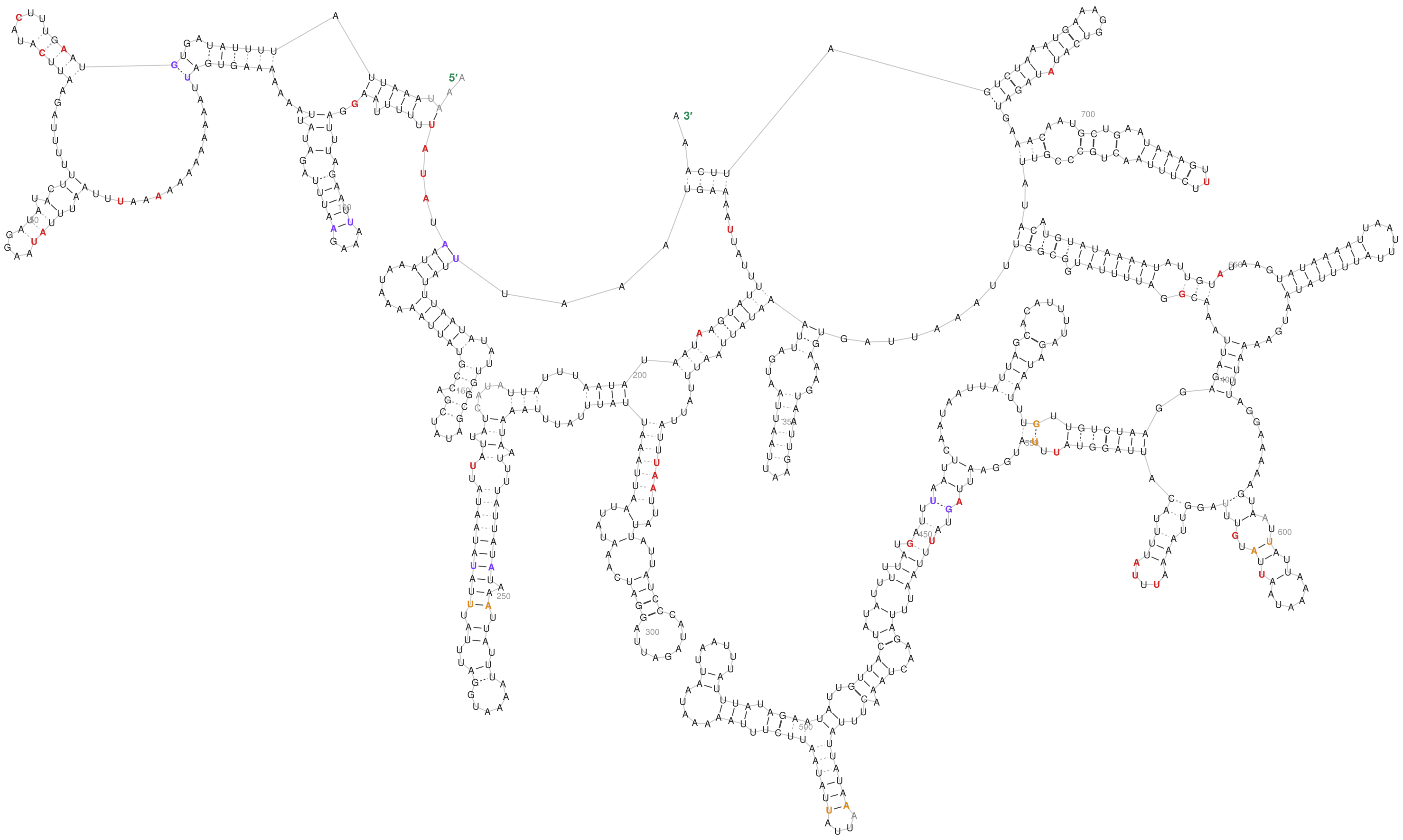



Dark lines = template-supported pairs (thick = G–C, dashed = G–U); light grey dashed = MFE fill-in, not template-supported. Colours apply to template pairs. Layout: ViennaRNA RNApuzzler.

**Figure S7C.** Secondary structure of the 12S rRNA of *X. moutoni*; conventions as in Fig. S7A, with colours relative to *X. oxyodontes*.

*Xenos moutoni mitochondrial 16S rRNA*

1206 nt, 217 template base pairs (≥2 insect CRW models; dark lines) + 126 thermodynamic fill-in pairs (grey dashed). Colours vs X. oxyodontes: CBC (3), hemi-CBC (12), pair not canonical in other species (6), substitution, indel

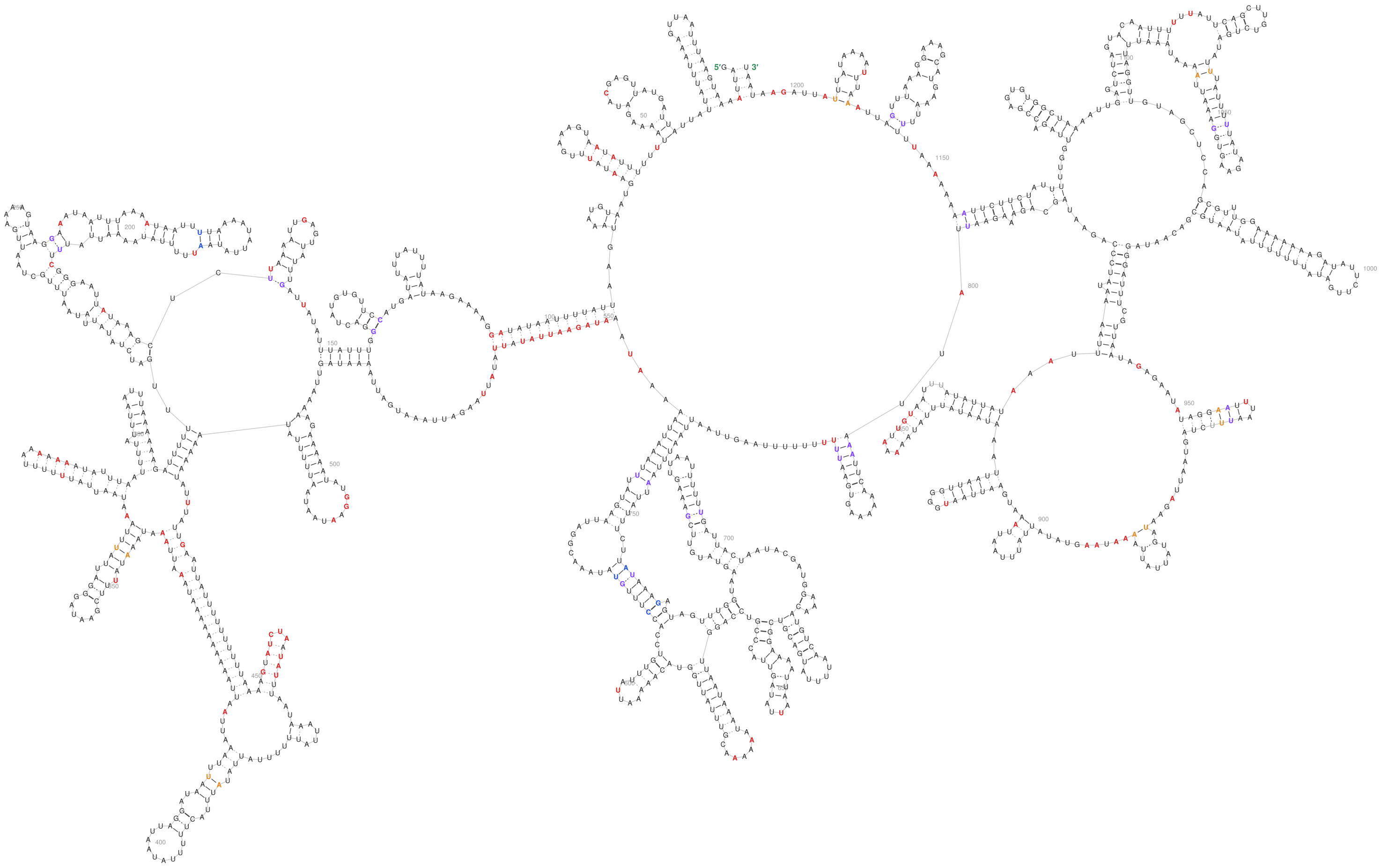



Dark lines = template-supported pairs (thick = G–C, dashed = G–U); light grey dashed = MFE fill-in, not template-supported. Colours apply to template pairs. Layout: ViennaRNA RNApuzzler.

**Figure S7D.** Secondary structure of the 16S rRNA of *X. moutoni*; conventions as in Fig. S7C.

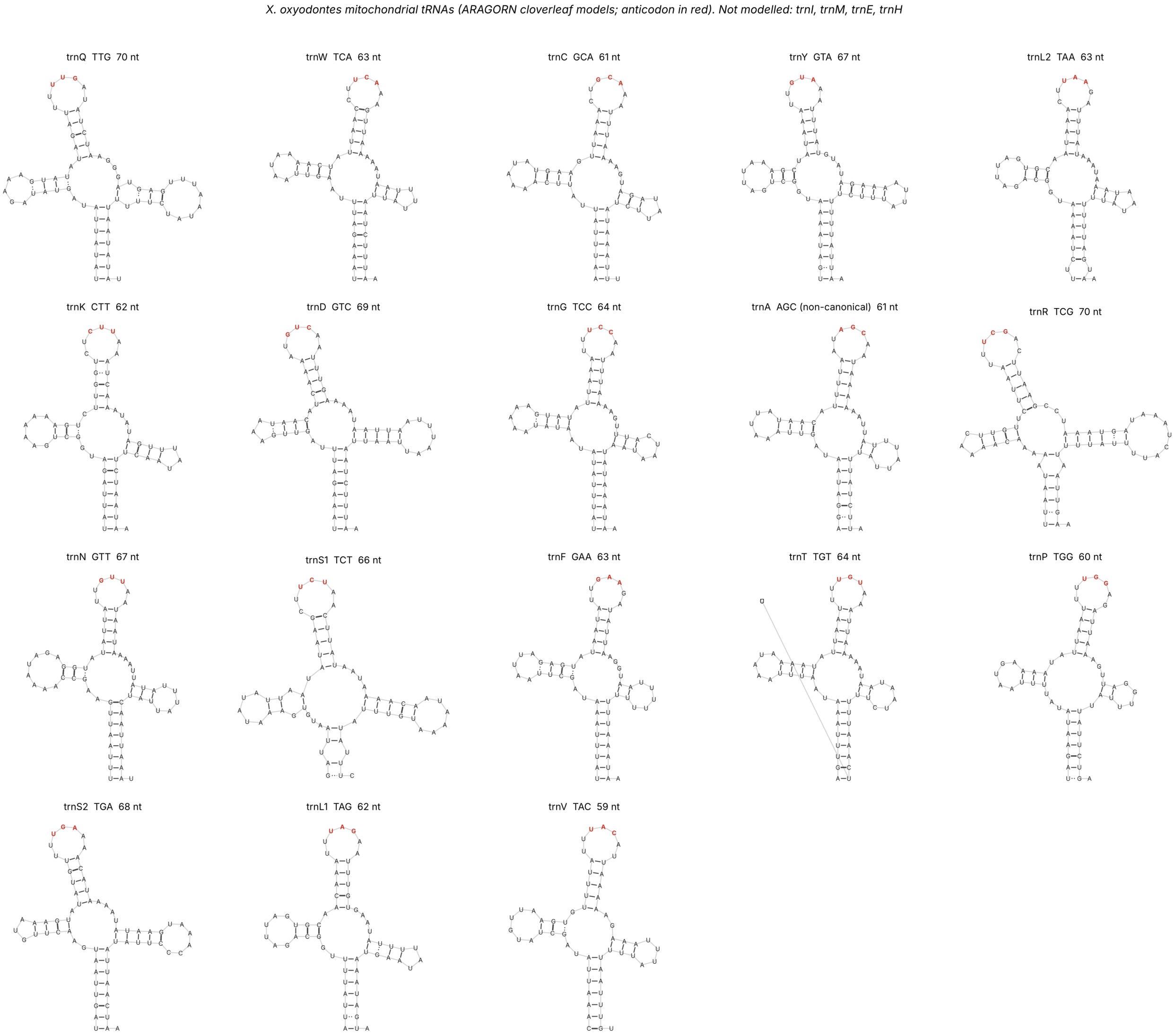


**Figure S8.** Cloverleaf structures of the tRNAs of *X. oxyodontes* predicted by ARAGORN (trnE and trnH not modelled).

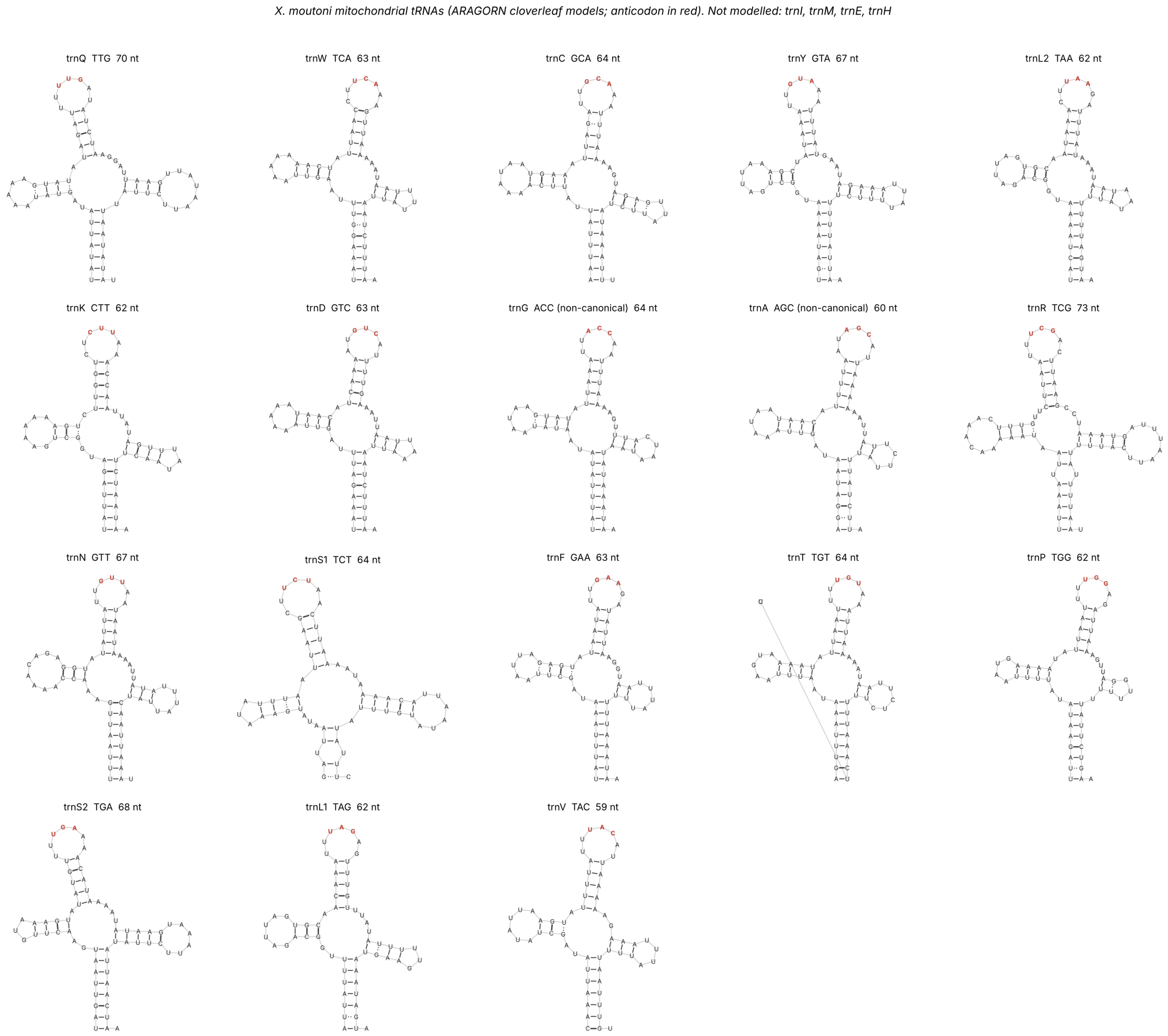


**Figure S9.** Cloverleaf structures of the tRNAs of *X. moutoni*.

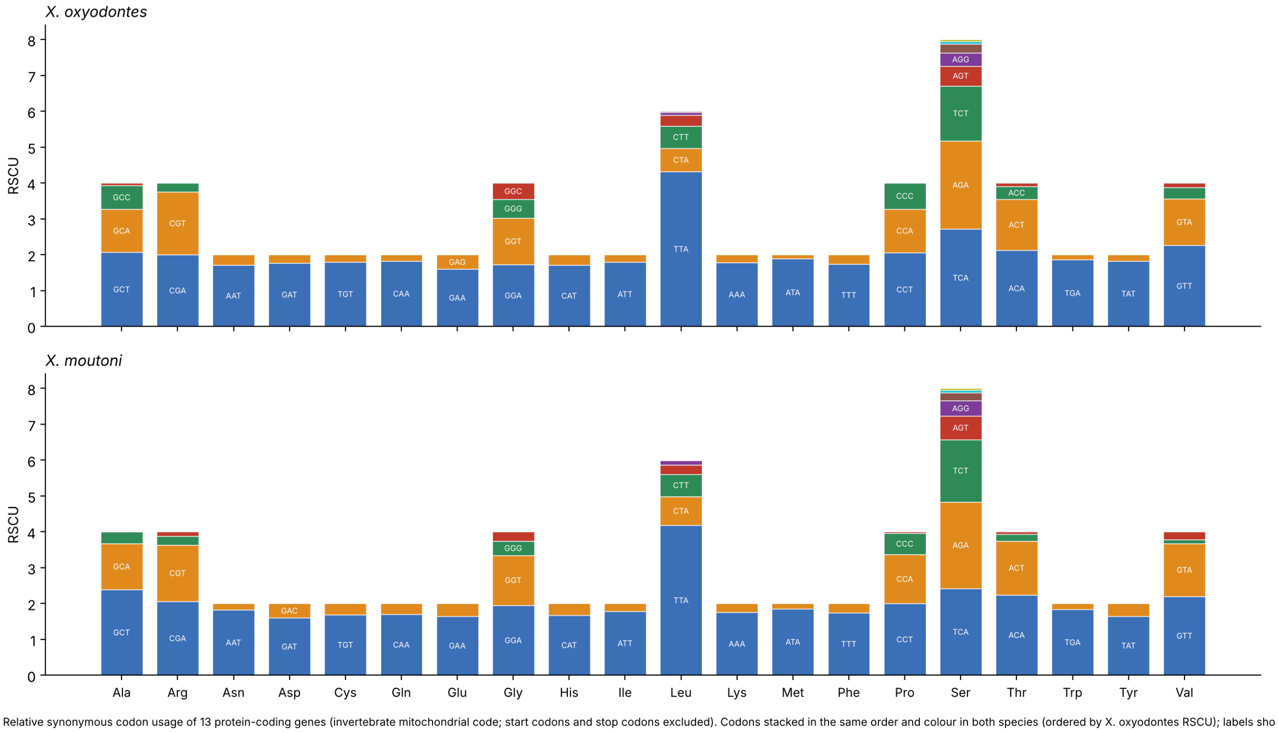


**Figure S10.** Relative synonymous codon usage of the 13 protein-coding genes of the two species (codon order and colours fixed from *X. oxyodontes*).

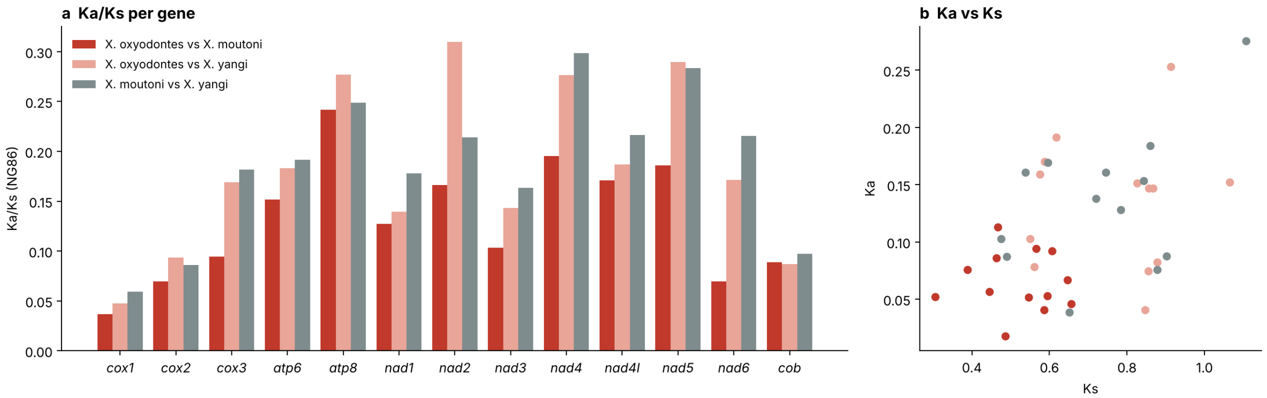


**Figure S11.** Nonsynonymous/synonymous substitution ratios (Nei–Gojobori) per gene for the three pairwise comparisons among *X. oxyodontes*, *X. moutoni* and *X. yangi* (a), and Ka against Ks (b).

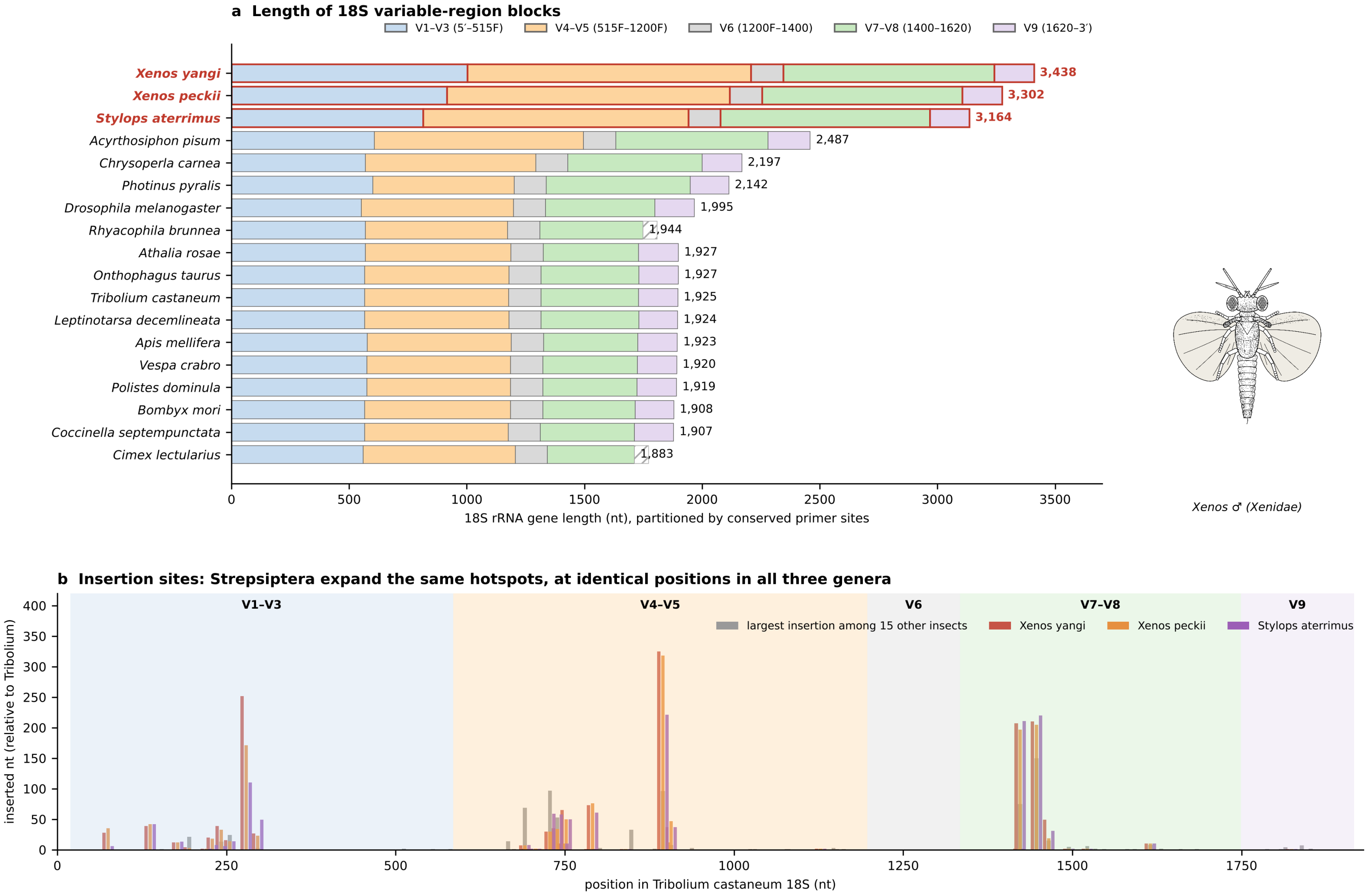


**Figure S12.** Length of strepsipteran 18S rRNA. (a) Gene length partitioned by conserved primer sites into variable-region blocks. (b) Inserted nucleotides relative to *Tribolium castaneum* along the alignment; grey bars show the largest insertion among 15 other insects.

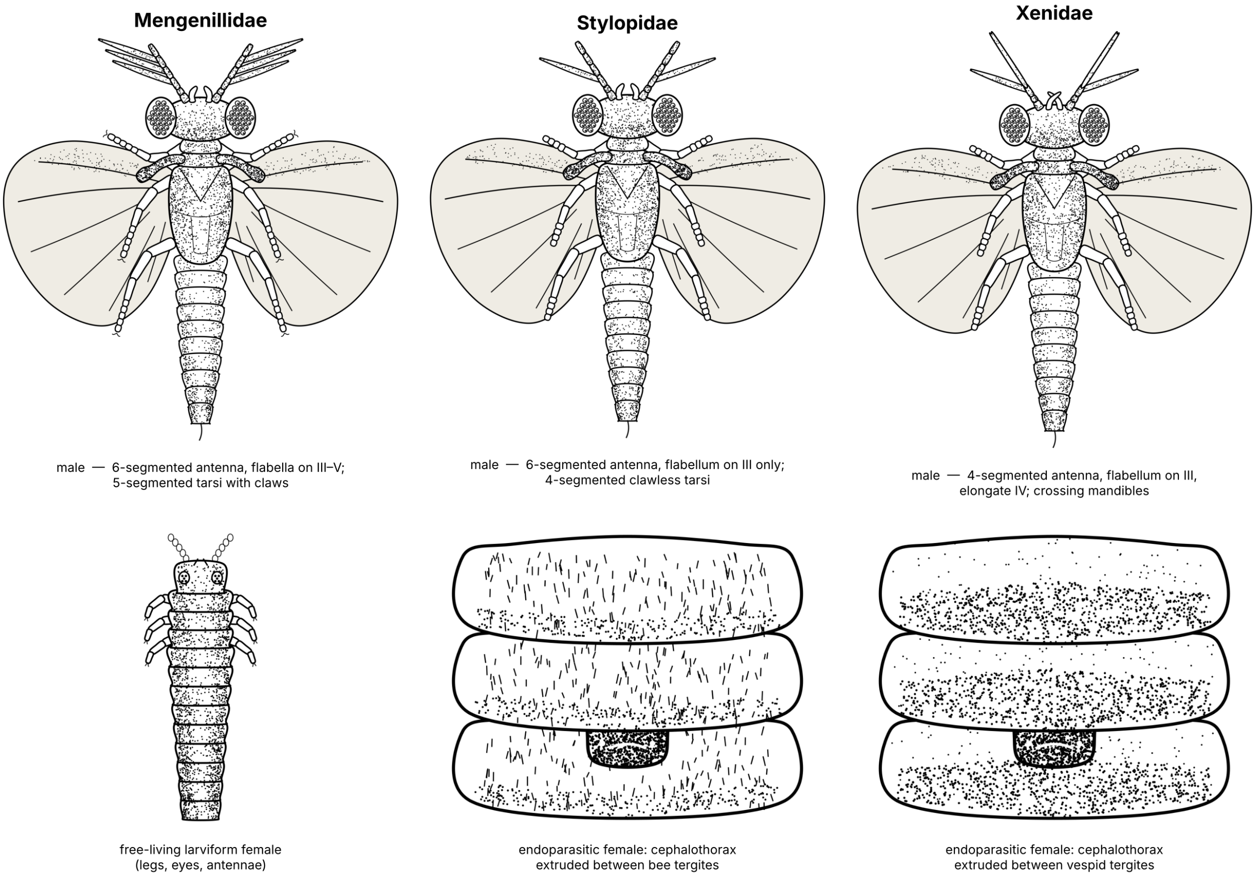



**Figure S13.** Original schematic illustrations of strepsipteran males (top) and females (bottom) by family, showing the diagnostic antennal and tarsal characters used here. Drawings are schematic and not based on individual specimens.

### Supplementary tables

**Table S1.** Taxa and data sources for the matched mitochondrial, rRNA and nuclear analyses. The 43-terminal mitochondrial data set (Fig. S3) used the RefSeq/GenBank mitogenomes named in the figure.

| Code | Species | Order | Nuclear data (assembly) | Mitogenome |
|---|---|---|---|---|
| Tcas | *Tribolium castaneum* | Coleoptera | GCF_031307605.1 (RefSeq proteome) | NC_003081 |
| Ldec | *Leptinotarsa decemlineata* | Coleoptera | GCF_025532065.1 (RefSeq proteome) | PZ790613 |
| Otau | *Onthophagus taurus* | Coleoptera | GCF_036711975.1 (RefSeq proteome) | MN842144 |
| Csep | *Coccinella septempunctata* | Coleoptera | GCF_907165205.1 (RefSeq proteome) | OU015583 |
| Ppyr | *Photinus pyralis* | Coleoptera | GCF_008802855.1 (RefSeq proteome) | KY778696 |
| Apla | *Agrilus planipennis* | Coleoptera | GCF_000699045.2 (RefSeq proteome) | NC_030758 |
| Aros | *Athalia rosae* | Hymenoptera | GCF_917208135.1 (RefSeq proteome) | OU795008 |
| Amel | *Apis mellifera* | Hymenoptera | GCF_003254395.2 (RefSeq proteome) | NC_061380 |
| Nvit | *Nasonia vitripennis* | Hymenoptera | GCF_009193385.2 (RefSeq proteome) | NC_066201 |
| Pdom | *Polistes dominula* | Hymenoptera | GCF_049000335.1 (RefSeq proteome) | assembly-derived (NW_028301102.1) |
| Vcra | *Vespa crabro* | Hymenoptera | GCF_910589235.1 (RefSeq proteome) | OU342425 |
| Ccar | *Chrysoperla carnea* | Neuroptera | GCF_905475395.1 (RefSeq proteome) | FR997760 |
| Dmel | *Drosophila melanogaster* | Diptera | GCF_000001215.4 (RefSeq proteome) | NC_024511 |
| Agam | *Anopheles gambiae* | Diptera | GCF_943734735.2 (RefSeq proteome) | NC_083487 |
| Bmor | *Bombyx mori* | Lepidoptera | GCF_030269925.1 (RefSeq proteome) | NC_002355 |
| Rbru | *Rhyacophila brunnea* | Trichoptera | GCF_057557595.1 (RefSeq proteome) | assembly-derived |
| Cfel | *Ctenocephalides felis* | Siphonaptera | GCF_003426905.1 (RefSeq proteome) | NC_049858 |
| Acyr | *Acyrthosiphon pisum* | Hemiptera | GCF_005508785.2 (RefSeq proteome) | assembly-derived |
| Clec | *Cimex lectularius* | Hemiptera | GCF_000648675.2 (RefSeq proteome) | NC_030043 |
| Xyan | *Xenos yangi* | Strepsiptera | GCA_062093096.1 (TBLASTN) | NC_067052 |
| Xpec | *Xenos peckii* | Strepsiptera | GCA_040167675.1 (TBLASTN) | CM079275 |
| Sate | *Stylops aterrimus* | Strepsiptera | GCA_965240395.1 (TBLASTN) | OZ251264 |
| Mmol | *Mengenilla moldrzyki* | Strepsiptera | GCA_000281935.1 (TBLASTN) | NC_018545 |
| Xoxy | *Xenos oxyodontes* | Strepsiptera | – | this study |
| Xmou | *Xenos moutoni* | Strepsiptera | – | this study |
| – | *Priacma serrata* | Coleoptera (Archostemata) | GCA_000281835.1 (TBLASTN; 32-taxon set only) | – |
| – | *Dromius quadrimaculatus* | Coleoptera (Adephaga) | GCA_963989225.1 (TBLASTN; 32-taxon set only) | – |
| – | *Metoecus paradoxus* | Coleoptera (Ripiphoridae) | GCA_965282865.1 (TBLASTN; 32-taxon set only) | – |
| – | *Mylabris quadripunctata* | Coleoptera (Meloidae) | GCA_977015545.1 (TBLASTN; 32-taxon set only) | – |
| – | *Hycleus marcipoli* | Coleoptera (Meloidae) | GCA_051167335.1 (TBLASTN; 32-taxon set only) | – |
| – | *Sisyra terminalis* | Neuroptera | GCA_958496175.1 (TBLASTN; 32-taxon set only) | – |
| – | *Osmylus fulvicephalus* | Neuroptera | GCA_977109365.1 (TBLASTN; 32-taxon set only) | – |
| – | *Sialis lutaria* | Megaloptera | GCA_949319165.1 (TBLASTN; 32-taxon set only) | – |
| – | *Xanthostigma xanthostigma* | Raphidioptera | GCA_963575645.1 (TBLASTN; 32-taxon set only) | – |

**Table S2.** Base composition and skews by region, codon position and gene.

| Species | Region | Strand | Length (bp) | A+T % | AT-skew | GC-skew |
|---|---|---|---|---|---|---|
| X. oxyodontes | whole genome | | 15412 | 82.2 | 0.062 | -0.324 |
| X. oxyodontes | PCGs (all) | | 10670 | 80.5 | -0.104 | -0.052 |
| X. oxyodontes | rRNAs | | 1936 | 83.8 | -0.025 | 0.412 |
| X. oxyodontes | tRNAs | | 1249 | 84.9 | 0.021 | 0.259 |
| X. oxyodontes | CR | | 1552 | 90.2 | 0.104 | -0.250 |
| X. oxyodontes | PCG codon pos 1 | J-strand genes | 2191 | 77.6 | 0.141 | -0.143 |
| X. oxyodontes | PCG codon pos 2 | J-strand genes | 2191 | 72.2 | -0.330 | -0.199 |
| X. oxyodontes | PCG codon pos 3 | J-strand genes | 2191 | 88.6 | 0.052 | -0.784 |
| X. oxyodontes | PCG codon pos 1 | N-strand genes | 1364 | 78.4 | -0.081 | 0.451 |

| Species | Region | Strand | Length (bp) | A+T % | AT-skew | GC-skew |
| --- | --- | --- | --- | --- | --- | --- |
| X. oxyodontes | PCG codon pos 2 | N-strand genes | 1364 | 77.6 | -0.449 | 0.148 |
| X. oxyodontes | PCG codon pos 3 | N-strand genes | 1364 | 90.2 | -0.119 | 0.759 |
| X. oxyodontes | nad2 | + | 906 | 84.0 | 0.014 | -0.283 |
| X. oxyodontes | cox1 | + | 1518 | 74.5 | -0.088 | -0.152 |
| X. oxyodontes | cox2 | + | 656 | 78.0 | 0.023 | -0.222 |
| X. oxyodontes | atp8 | + | 150 | 88.7 | -0.008 | -0.529 |
| X. oxyodontes | atp6 | + | 636 | 81.0 | -0.045 | -0.421 |
| X. oxyodontes | cox3 | + | 754 | 80.4 | -0.040 | -0.270 |
| X. oxyodontes | nad3 | + | 351 | 83.8 | 0.048 | -0.193 |
| X. oxyodontes | nad5 | - | 1612 | 81.9 | -0.202 | 0.315 |
| X. oxyodontes | nad4 | - | 1270 | 83.2 | -0.200 | 0.343 |
| X. oxyodontes | nad4l | - | 273 | 85.3 | -0.270 | 0.650 |
| X. oxyodontes | nad6 | + | 498 | 84.7 | 0.057 | -0.553 |
| X. oxyodontes | cob | + | 1107 | 77.1 | -0.114 | -0.402 |
| X. oxyodontes | nad1 | - | 939 | 80.0 | -0.228 | 0.468 |
| X. moutoni | whole genome | | 15648 | 82.1 | 0.061 | -0.354 |
| X. moutoni | PCGs (all) | | 10661 | 80.0 | -0.105 | -0.062 |
| X. moutoni | rRNAs | | 1944 | 84.3 | -0.007 | 0.403 |
| X. moutoni | tRNAs | | 1246 | 84.9 | 0.008 | 0.245 |
| X. moutoni | CR | | 1513 | 90.1 | 0.080 | -0.573 |
| X. moutoni | PCG codon pos 1 | J-strand genes | 2194 | 76.0 | 0.145 | -0.167 |
| X. moutoni | PCG codon pos 2 | J-strand genes | 2194 | 71.6 | -0.330 | -0.199 |
| X. moutoni | PCG codon pos 3 | J-strand genes | 2194 | 88.9 | 0.062 | -0.852 |
| X. moutoni | PCG codon pos 1 | N-strand genes | 1358 | 78.1 | -0.105 | 0.448 |
| X. moutoni | PCG codon pos 2 | N-strand genes | 1358 | 77.1 | -0.448 | 0.138 |
| X. moutoni | PCG codon pos 3 | N-strand genes | 1358 | 90.0 | -0.129 | 0.824 |
| X. moutoni | nad2 | + | 909 | 82.0 | 0.026 | -0.232 |
| X. moutoni | cox1 | + | 1518 | 74.3 | -0.092 | -0.185 |
| X. moutoni | cox2 | + | 656 | 77.6 | 0.073 | -0.252 |
| X. moutoni | atp8 | + | 150 | 89.3 | 0.060 | -0.500 |
| X. moutoni | atp6 | + | 642 | 78.8 | -0.024 | -0.485 |
| X. moutoni | cox3 | + | 754 | 79.8 | -0.063 | -0.276 |
| X. moutoni | nad3 | + | 354 | 81.9 | 0.041 | -0.250 |
| X. moutoni | nad5 | - | 1615 | 80.9 | -0.228 | 0.353 |
| X. moutoni | nad4 | - | 1267 | 83.3 | -0.209 | 0.349 |
| X. moutoni | nad4l | - | 273 | 85.7 | -0.248 | 0.692 |
| X. moutoni | nad6 | + | 498 | 86.5 | 0.035 | -0.463 |
| X. moutoni | cob | + | 1104 | 76.8 | -0.111 | -0.430 |
| X. moutoni | nad1 | - | 921 | 80.0 | -0.221 | 0.424 |

**Table S3.** Nonsynonymous (Ka) and synonymous (Ks) distances (Nei–Gojobori, genetic code 5).

| Gene | Species 1 | Species 2 | Codons | p (nt) | Ka | Ks | Ka/Ks |
| --- | --- | --- | --- | --- | --- | --- | --- |
| nad2 | *X. oxyodontes* | *X. moutoni* | 301 | 0.1451 | 0.0940 | 0.5660 | 0.1661 |
| nad2 | *X. oxyodontes* | *X. yangi* | 301 | 0.2171 | 0.1912 | 0.6171 | 0.3098 |
| nad2 | *X. moutoni* | *X. yangi* | 302 | 0.2318 | 0.1841 | 0.8599 | 0.2141 |
| cox1 | *X. oxyodontes* | *X. moutoni* | 505 | 0.0904 | 0.0178 | 0.4867 | 0.0367 |
| cox1 | *X. oxyodontes* | *X. yangi* | 501 | 0.1391 | 0.0404 | 0.8470 | 0.0477 |
| cox1 | *X. moutoni* | *X. yangi* | 501 | 0.1231 | 0.0387 | 0.6511 | 0.0594 |
| cox2 | *X. oxyodontes* | *X. moutoni* | 218 | 0.1086 | 0.0406 | 0.5857 | 0.0694 |
| cox2 | *X. oxyodontes* | *X. yangi* | 217 | 0.1613 | 0.0821 | 0.8785 | 0.0934 |
| cox2 | *X. moutoni* | *X. yangi* | 217 | 0.1567 | 0.0758 | 0.8785 | 0.0862 |
| atp8 | *X. oxyodontes* | *X. moutoni* | 49 | 0.1429 | 0.1129 | 0.4674 | 0.2416 |
| atp8 | *X. oxyodontes* | *X. yangi* | 49 | 0.2653 | 0.2532 | 0.9136 | 0.2771 |
| atp8 | *X. moutoni* | *X. yangi* | 49 | 0.2857 | 0.2753 | 1.1069 | 0.2487 |
| atp6 | *X. oxyodontes* | *X. moutoni* | 211 | 0.1517 | 0.0920 | 0.6067 | 0.1517 |
| atp6 | *X. oxyodontes* | *X. yangi* | 211 | 0.2070 | 0.1512 | 0.8260 | 0.1831 |
| atp6 | *X. moutoni* | *X. yangi* | 212 | 0.1918 | 0.1380 | 0.7207 | 0.1914 |
| cox3 | *X. oxyodontes* | *X. moutoni* | 251 | 0.1129 | 0.0515 | 0.5461 | 0.0944 |

| Gene | Species 1 | Species 2 | Codons | p (nt) | Ka | Ks | Ka/Ks |
|---|---|---|---|---|---|---|---|
| cox3 | *X. oxyodontes* | *X. yangi* | 251 | 0.2045 | 0.1466 | 0.8678 | 0.1690 |
| cox3 | *X. moutoni* | *X. yangi* | 251 | 0.2085 | 0.1534 | 0.8435 | 0.1819 |
| nad3 | *X. oxyodontes* | *X. moutoni* | 114 | 0.1287 | 0.0667 | 0.6467 | 0.1032 |
| nad3 | *X. oxyodontes* | *X. yangi* | 111 | 0.2132 | 0.1522 | 1.0644 | 0.1430 |
| nad3 | *X. moutoni* | *X. yangi* | 114 | 0.1842 | 0.1281 | 0.7845 | 0.1632 |
| nad5 | *X. oxyodontes* | *X. moutoni* | 537 | 0.1310 | 0.0861 | 0.4637 | 0.1858 |
| nad5 | *X. oxyodontes* | *X. yangi* | 536 | 0.1996 | 0.1702 | 0.5876 | 0.2896 |
| nad5 | *X. moutoni* | *X. yangi* | 537 | 0.1999 | 0.1691 | 0.5965 | 0.2836 |
| nad4 | *X. oxyodontes* | *X. moutoni* | 422 | 0.1145 | 0.0758 | 0.3885 | 0.1951 |
| nad4 | *X. oxyodontes* | *X. yangi* | 423 | 0.1907 | 0.1590 | 0.5750 | 0.2766 |
| nad4 | *X. moutoni* | *X. yangi* | 422 | 0.1888 | 0.1605 | 0.5377 | 0.2984 |
| nad4l | *X. oxyodontes* | *X. moutoni* | 90 | 0.0889 | 0.0522 | 0.3053 | 0.1710 |
| nad4l | *X. oxyodontes* | *X. yangi* | 90 | 0.1519 | 0.1028 | 0.5497 | 0.1870 |
| nad4l | *X. moutoni* | *X. yangi* | 90 | 0.1444 | 0.1027 | 0.4748 | 0.2163 |
| nad6 | *X. oxyodontes* | *X. moutoni* | 165 | 0.1152 | 0.0457 | 0.6563 | 0.0697 |
| nad6 | *X. oxyodontes* | *X. yangi* | 162 | 0.2016 | 0.1467 | 0.8558 | 0.1714 |
| nad6 | *X. moutoni* | *X. yangi* | 162 | 0.2037 | 0.1608 | 0.7454 | 0.2157 |
| cob | *X. oxyodontes* | *X. moutoni* | 367 | 0.1235 | 0.0528 | 0.5941 | 0.0889 |
| cob | *X. oxyodontes* | *X. yangi* | 368 | 0.1576 | 0.0745 | 0.8556 | 0.0871 |
| cob | *X. moutoni* | *X. yangi* | 367 | 0.1717 | 0.0877 | 0.9025 | 0.0972 |
| nad1 | *X. oxyodontes* | *X. moutoni* | 306 | 0.1089 | 0.0566 | 0.4448 | 0.1272 |
| nad1 | *X. oxyodontes* | *X. yangi* | 306 | 0.1362 | 0.0782 | 0.5604 | 0.1395 |
| nad1 | *X. moutoni* | *X. yangi* | 306 | 0.1362 | 0.0871 | 0.4894 | 0.1780 |

**Table S4.** tRNA secondary-structure features (ARAGORN models).

| Species | tRNA | Anticodon | Length | Acceptor bp | DHU stem | DHU loop | AC stem | TΨC stem | TΨC loop | Note |
|---|---|---|---|---|---|---|---|---|---|---|
| X. oxyodontes | trnQ | TTG | 70 | 7 | 4 | 5 | 5 | 4 | 8 | |
| X. oxyodontes | trnW | TCA | 63 | 8 | 4 | 5 | 5 | 3 | 3 | |
| X. oxyodontes | trnC | GCA | 61 | 7 | 4 | 5 | 5 | 3 | 3 | |
| X. oxyodontes | trnY | GTA | 67 | 8 | 3 | 6 | 5 | 5 | 4 | |
| X. oxyodontes | trnL2 | TAA | 63 | 7 | 3 | 6 | 5 | 3 | 3 | |
| X. oxyodontes | trnK | CTT | 62 | 7 | 3 | 6 | 5 | 4 | 3 | |
| X. oxyodontes | trnD | GTC | 69 | 8 | 4 | 3 | 5 | 5 | 7 | |
| X. oxyodontes | trnG | TCC | 64 | 8 | 4 | 5 | 5 | 3 | 4 | |
| X. oxyodontes | trnS1 | TCT | 66 | 4 | 3 | 5 | 5 | 5 | 6 | |
| X. oxyodontes | trnR | TCG | 70 | 6 | 4 | 3 | 5 | 6 | 9 | |
| X. oxyodontes | trnN | GTT | 67 | 8 | 3 | 8 | 5 | 3 | 5 | |
| X. oxyodontes | trnE | | | | | | | | | not modelled (no cloverleaf recovered) |
| X. oxyodontes | trnA | AGC | 61 | 7 | 4 | 5 | 5 | 2 | 5 | reduced TΨC stem; non-canonical anticodon (AGC) |
| X. oxyodontes | trnF | GAA | 63 | 8 | 4 | 5 | 5 | 2 | 5 | reduced TΨC stem |
| X. oxyodontes | trnH | | | | | | | | | not modelled (no cloverleaf recovered) |
| X. oxyodontes | trnT | TGT | 64 | 8 | 4 | 5 | 5 | 2 | 5 | reduced TΨC stem |
| X. oxyodontes | trnP | TGG | 60 | 7 | 3 | 5 | 5 | 2 | 4 | reduced TΨC stem |
| X. oxyodontes | trnS2 | TGA | 68 | 8 | 4 | 3 | 5 | 5 | 6 | |
| X. oxyodontes | trnL1 | TAG | 62 | 7 | 3 | 6 | 5 | 4 | 3 | |
| X. oxyodontes | trnV | TAC | 59 | 7 | 3 | 6 | 5 | 3 | 4 | |
| X. moutoni | trnQ | TTG | 70 | 7 | 4 | 5 | 5 | 4 | 8 | |
| X. moutoni | trnW | TCA | 63 | 8 | 4 | 5 | 5 | 3 | 3 | |
| X. moutoni | trnC | GCA | 64 | 7 | 4 | 6 | 5 | 4 | 3 | |
| X. moutoni | trnY | GTA | 67 | 8 | 3 | 6 | 5 | 5 | 4 | |
| X. moutoni | trnL2 | TAA | 62 | 8 | 3 | 6 | 5 | 3 | 3 | |
| X. moutoni | trnK | CTT | 62 | 7 | 3 | 6 | 5 | 4 | 3 | |
| X. moutoni | trnD | GTC | 63 | 8 | 4 | 5 | 5 | 3 | 3 | |
| X. moutoni | trnG | ACC | 64 | 8 | 4 | 5 | 5 | 3 | 4 | non-canonical anticodon (ACC) |
| X. moutoni | trnS1 | TCT | 64 | 4 | 4 | 3 | 5 | 5 | 6 | |

| Species | tRNA | Anticodon | Length | Acceptor bp | DHU stem | DHU loop | AC stem | TΨC stem | TΨC loop | Note |
|---|---|---|---|---|---|---|---|---|---|---|
| X. moutoni | trnR | TCG | 73 | 11 | 4 | 7 | 5 | 5 | 8 | |
| X. moutoni | trnN | GTT | 67 | 8 | 3 | 8 | 5 | 3 | 5 | |
| X. moutoni | trnE | | | | | | | | | not modelled (no cloverleaf recovered) |
| X. moutoni | trnA | AGC | 60 | 7 | 4 | 5 | 5 | 2 | 4 | reduced TΨC stem; non-canonical anticodon (AGC) |
| X. moutoni | trnF | GAA | 63 | 8 | 4 | 5 | 5 | 2 | 5 | reduced TΨC stem |
| X. moutoni | trnH | | | | | | | | | not modelled (no cloverleaf recovered) |
| X. moutoni | trnT | TGT | 64 | 8 | 4 | 5 | 5 | 2 | 5 | reduced TΨC stem |
| X. moutoni | trnP | TGG | 62 | 8 | 4 | 4 | 5 | 2 | 3 | reduced TΨC stem |
| X. moutoni | trnS2 | TGA | 68 | 8 | 4 | 3 | 5 | 5 | 6 | |
| X. moutoni | trnL1 | TAG | 62 | 7 | 3 | 6 | 5 | 4 | 3 | |
| X. moutoni | trnV | TAC | 59 | 7 | 3 | 6 | 5 | 3 | 4 | |

**Table S5.** Length (nt) of 18S rRNA blocks between conserved primer sites (the sites, 28 nt in total, are not counted).

| taxon | order | total_nt | V1–V3 (5′–515F) | V4–V5 (515F–1200F) | V6 (1200F–1400) | V7–V8 (1400–1620) | V9 (1620–3′) |
|---|---|---|---|---|---|---|---|
| Tcas | Coleoptera | 1925 | 566 | 612 | 137 | 415 | 167 |
| Ldec | Coleoptera | 1924 | 566 | 613 | 137 | 415 | 165 |
| Otau | Coleoptera | 1927 | 566 | 613 | 137 | 416 | 167 |
| Csep | Coleoptera | 1907 | 566 | 610 | 137 | 399 | 167 |
| Ppyr | Coleoptera | 2142 | 601 | 600 | 137 | 612 | 164 |
| Aros | Hymenoptera | 1927 | 570 | 618 | 137 | 405 | 169 |
| Amel | Hymenoptera | 1923 | 577 | 612 | 137 | 401 | 168 |
| Pdom | Hymenoptera | 1919 | 576 | 610 | 137 | 401 | 167 |
| Vcra | Hymenoptera | 1920 | 576 | 610 | 137 | 402 | 167 |
| Ccar | Neuroptera | 2197 | 570 | 723 | 137 | 571 | 168 |
| Dmel | Diptera | 1995 | 552 | 647 | 136 | 464 | 168 |
| Bmor | Lepidoptera | 1908 | 566 | 620 | 137 | 392 | 165 |
| Rbru | Trichoptera | 1944 | 569 | 605 | 137 | 438 | incomplete |
| Acyr | Hemiptera | 2487 | 607 | 889 | 137 | 647 | 179 |
| Clec | Hemiptera | 1883 | 559 | 647 | 137 | 369 | incomplete |
| Xyan | Strepsiptera | 3438 | 1003 | 1205 | 137 | 897 | 168 |
| Sate | Strepsiptera | 3164 | 815 | 1126 | 137 | 890 | 168 |
| Xpec | Strepsiptera | 3302 | 916 | 1201 | 137 | 852 | 168 |

**Table S6.** Per-taxon composition, $\chi^2$ composition tests (IQ-TREE) and relative root-to-tip lengths. Total RCFV: mitochondrial 0.104, nuclear 0.023.

| Code | Species | Order | mt PCG A+T % | mt pos3 A+T % | mt AA taxon RCFV | mt AA $\chi^2$ test | mt root-tip (rel.) | nuc AA taxon RCFV | nuc AA $\chi^2$ test | nuc root-tip (rel.) |
|---|---|---|---|---|---|---|---|---|---|---|
| Apla | Agrilus planipennis | Coleoptera | 69.3 | 78.9 | 0.0059 | failed (0.00%) | 0.96 | 0.0003 | passed (33.27%) | 1.03 |
| Csep | Coccinella septempunctata | Coleoptera | 76.2 | 88.8 | 0.0017 | passed (97.78%) | 1.17 | 0.0004 | failed (3.04%) | 1.11 |
| Dqua | Dromius quadrimaculatus | Coleoptera | | | | | | 0.0004 | passed (18.86%) | 0.92 |
| Hmar | Hycleus marcipoli | Coleoptera | | | | | | 0.0006 | failed (0.00%) | 1.09 |
| Ldec | Leptinotarsa decemlineata | Coleoptera | 74.5 | 87.6 | 0.0030 | passed (10.88%) | 1.03 | 0.0004 | failed (4.90%) | 1.06 |
| Mpar | Metoecus paradoxus | Coleoptera | | | | | | 0.0008 | failed (0.00%) | 1.12 |
| Mqua | Mylabris quadripunctata | Coleoptera | | | | | | 0.0007 | failed (0.00%) | 1.08 |
| Otau | Onthophagus taurus | Coleoptera | 76.4 | 91.8 | 0.0027 | passed (33.81%) | 0.93 | 0.0003 | passed (43.83%) | 1.04 |
| Ppyr | Photinus pyralis | Coleoptera | 73.7 | 86.3 | 0.0031 | passed (11.49%) | 1.09 | 0.0002 | passed (99.37%) | 1.01 |
| Pser | Priacma serrata | Coleoptera | | | | | | 0.0008 | failed (0.00%) | 1.13 |
| Tcas | Tribolium castaneum | Coleoptera | 68.6 | 76.3 | 0.0045 | failed (0.00%) | 1.03 | 0.0004 | passed (16.44%) | 0.98 |

| Code | Species | Order | mt PCG A+T % | mt pos3 A+T % | mt AA taxon RCFV | mt AA $\chi^2$ test | mt root-tip (rel.) | nuc AA taxon RCFV | nuc AA $\chi^2$ test | nuc root-tip (rel.) |
|---|---|---|---|---|---|---|---|---|---|---|
| Agam | Anopheles gambiae | Diptera | 75.1 | 92.4 | 0.0065 | failed (0.00%) | 0.92 | 0.0007 | failed (0.00%) | 1.16 |
| Dmel | Drosophila melanogaster | Diptera | 76.6 | 94.5 | 0.0059 | failed (0.00%) | 0.90 | 0.0006 | failed (0.00%) | 1.26 |
| Acyr | Acyrthosiphon pisum | Hemiptera | 83.0 | 95.2 | 0.0060 | failed (0.00%) | 1.38 | 0.0006 | failed (0.00%) | 0.98 |
| Clec | Cimex lectularius | Hemiptera | 71.1 | 80.8 | 0.0047 | failed (0.00%) | 0.00 | 0.0006 | failed (0.00%) | 0.00 |
| Amel | Apis mellifera | Hymenoptera | 82.5 | 95.6 | 0.0050 | failed (0.00%) | 1.80 | 0.0005 | failed (0.37%) | 0.90 |
| Aros | Athalia rosae | Hymenoptera | 79.3 | 95.2 | 0.0026 | passed (29.46%) | 0.97 | 0.0008 | failed (0.00%) | 0.84 |
| Nvit | Nasonia vitripennis | Hymenoptera | 78.9 | 92.1 | 0.0034 | failed (3.16%) | 1.22 | 0.0005 | failed (0.02%) | 0.96 |
| Pdom | Polistes dominula | Hymenoptera | 79.9 | 93.8 | 0.0023 | passed (84.84%) | 1.41 | 0.0005 | failed (0.09%) | 0.91 |
| Vcra | Vespa crabro | Hymenoptera | 75.9 | 88.9 | 0.0025 | passed (87.71%) | 1.37 | 0.0005 | failed (0.01%) | 0.90 |
| Bmor | Bombyx mori | Lepidoptera | 78.9 | 92.8 | 0.0026 | passed (62.83%) | 0.89 | 0.0015 | failed (0.00%) | 1.21 |
| Slut | Sialis lutaria | Megaloptera | | | | | | 0.0003 | passed (20.00%) | 0.99 |
| Ccar | Chrysoperla carnea | Neuroptera | 76.7 | 94.6 | 0.0055 | failed (0.00%) | 0.87 | 0.0003 | passed (40.66%) | 0.93 |
| Ofur | Osmylus fulvicephalus | Neuroptera | | | | | | 0.0006 | failed (0.00%) | 0.97 |
| Ster | Sisyra terminalis | Neuroptera | | | | | | 0.0002 | passed (76.84%) | 1.00 |
| Xxan | Xanthostigma xanthostigma | Raphidioptera | | | | | | 0.0004 | failed (1.07%) | 0.94 |
| Cfel | Ctenocephalides felis | Siphonaptera | 78.7 | 94.7 | 0.0023 | passed (78.08%) | 0.91 | 0.0006 | failed (0.00%) | 1.00 |
| Mmol | Mengenilla moldrzyki | Strepsiptera | 79.7 | 88.5 | 0.0045 | failed (0.00%) | 1.40 | 0.0011 | failed (0.00%) | 1.62 |
| Sate | Stylops aterrimus | Strepsiptera | 79.7 | 89.3 | 0.0044 | failed (0.00%) | 1.96 | 0.0018 | failed (0.00%) | 1.64 |
| Xmou | Xenos moutoni (this study) | Strepsiptera | 79.9 | 89.2 | 0.0043 | failed (0.00%) | 2.04 | | | |
| Xoxy | Xenos oxyodontes (this study) | Strepsiptera | 80.4 | 89.1 | 0.0049 | failed (0.00%) | 2.04 | | | |
| Xpec | Xenos peckii | Strepsiptera | 83.1 | 96.3 | 0.0073 | failed (0.00%) | 2.15 | 0.0021 | failed (0.00%) | 1.63 |
| Xyan | Xenos yangi | Strepsiptera | 79.5 | 89.0 | 0.0047 | failed (0.00%) | 2.02 | 0.0021 | failed (0.00%) | 1.61 |
| Rbru | Rhyacophila brunnea | Trichoptera | | | 0.0031 | passed (6.77%) | 1.00 | 0.0012 | failed (0.00%) | 1.05 |

**Table S7.** Primers for verifying the CR–trnQ junction and recovering trnI/trnM. Tm by the SantaLucia nearest-neighbour model (50 mM $Na^+$, 1.5 mM $Mg^{2+}$, 0.2 mM dNTP, 250 nM primer). Positions refer to the reoriented mitogenomes (start at trnQ). U-F1/U-R1 match both species exactly.

| Name | Sequence (5′–3′) | nt | Tm (°C) | GC % | Region | Position *X. oxy* | Position *X. mou* | Use |
|---|---|---|---|---|---|---|---|---|
| U-F1 (both spp.) | CTAAAATACCGCCAAATTTAATCAC | 25 | 58.1 | 32 | rrnS | 13478 | 13746 | universal long-range, forward |
| U-R1 (both spp.) | ATCAATAAATGATTCATCAAAATTTTC | 27 | 55.2 | 19 | nad2 | 599 | 598 | universal long-range, reverse |
| Xo-LF | CTTTCCAGTAAATCTACTTTGTTACG | 26 | 59.0 | 35 | rrnS | 13148 | | X. oxyodontes long-range F |
| Xo-LR | TCATTTGGGGATAAAGCCTATTATAG | 26 | 59.2 | 35 | nad2 | 770 | | X. oxyodontes long-range R |
| Xo-SF | GCTCCTATATATACAATCAGAAATG | 25 | 55.8 | 32 | CR (unique) | 15009 | | X. oxyodontes junction F / seq |
| Xo-SR | CTTCTTATTATTCATCTACTATGGC | 25 | 55.7 | 32 | nad2 | 563 | | X. oxyodontes junction R / seq |
| Xm-LF | TTCCAGTATATCTACTTTGTTACGAC | 26 | 59.1 | 35 | rrnS | | 13415 | X. moutoni long-range F |
| Xm-LR | TTAATAGATCAGGAAATCAGAAGTGG | 26 | 59.3 | 35 | nad2 | | 347 | X. moutoni long-range R |
| Xm-SF | TTCTTAAAACATCTTATACCAATCC | 25 | 55.9 | 28 | CR (unique) | | 15403 | X. moutoni junction F / seq |
| Xm-SR | AATAGGCCAATCTTTAGAAATAAAG | 25 | 56.2 | 28 | nad2 | | 316 | X. moutoni junction R / seq |

**Table S8.** Primer pairs and expected product sizes. Sizes are minimal because the assemblies were joined inside $(TA)_n$ and trnI/trnM may add sequence. A long-range polymerase and annealing at ~52–54 °C are recommended for the ~2.5–3.1-kb products, followed by long-read or primer-walking sequencing through the $(TA)_n$ tracts.

| Primer pair | Species | Expected product (bp) | Heterodimer ΔG (kcal/mol) |
| --- | --- | --- | --- |
| U-F1 (both spp.) + U-R1 (both spp.) | *X. oxyodontes* | 2560 | -3.0 |
| U-F1 (both spp.) + U-R1 (both spp.) | *X. moutoni* | 2527 | -3.0 |
| Xo-LF + Xo-LR | *X. oxyodontes* | 3060 | -3.0 |
| Xo-SF + Xo-SR | *X. oxyodontes* | 991 | -2.0 |
| Xm-LF + Xm-LR | *X. moutoni* | 2606 | -3.1 |
| Xm-SF + Xm-SR | *X. moutoni* | 586 | -2.1 |

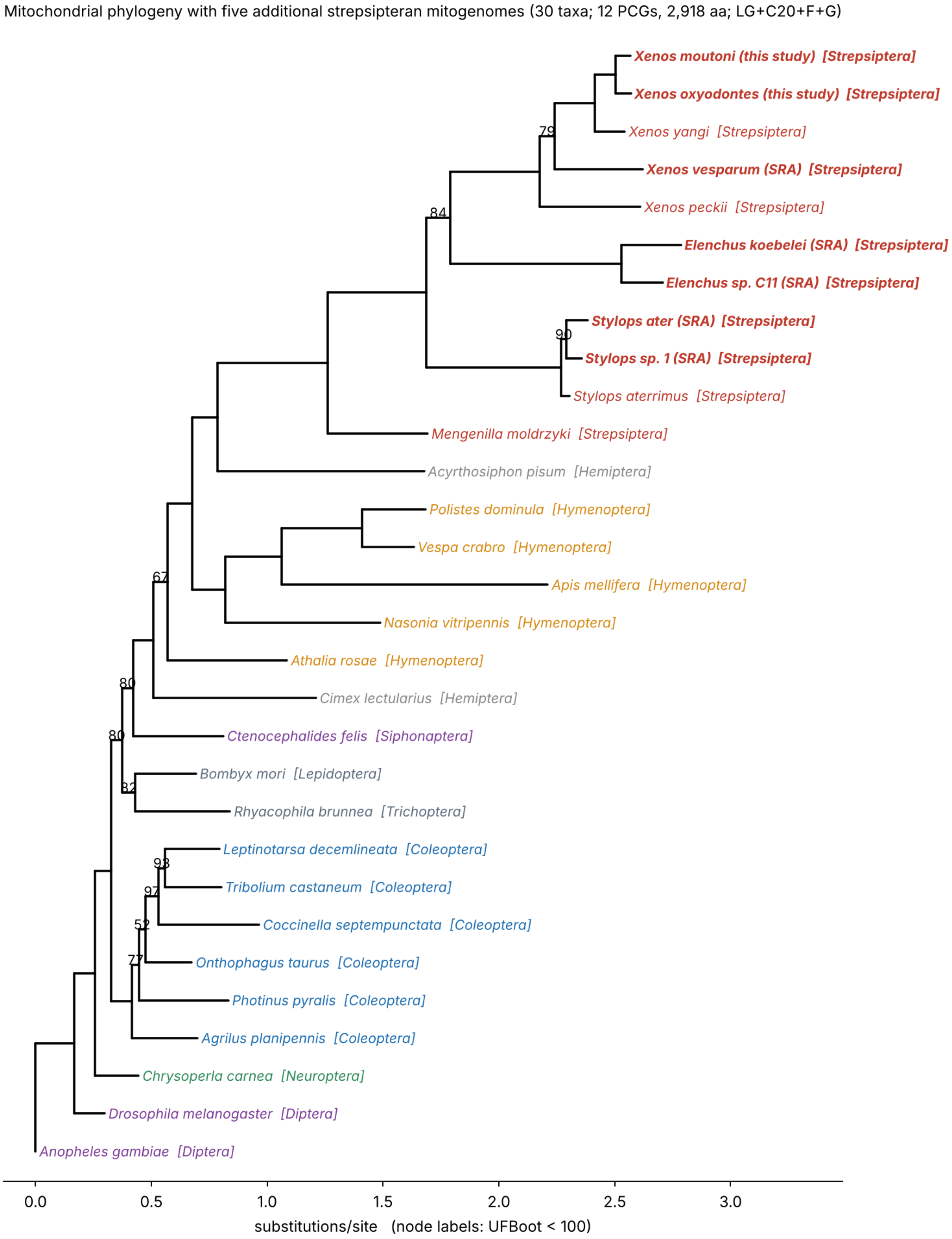



**Figure S14.** Mitochondrial phylogeny with five additional strepsipteran mitogenomes assembled from public reads (30 taxa; 12 PCGs, 2,918 aa; LG+C20+F+G; UFBoot 1,000, values below 100 shown). Strepsiptera are sister to *Acyrthosiphon* (UFBoot 100), as in the 25-taxon analysis (Fig. S1); the Coleopterida constraint is rejected ($\Delta$lnL 152.6, p-AU $7.4 \times 10^{-7}$). The tree is drawn rooted on *Anopheles* for display only. *Elenchus* is sister to *Xenos* (UFBoot 84), as in the broader analyses (Figs S3 and S16).

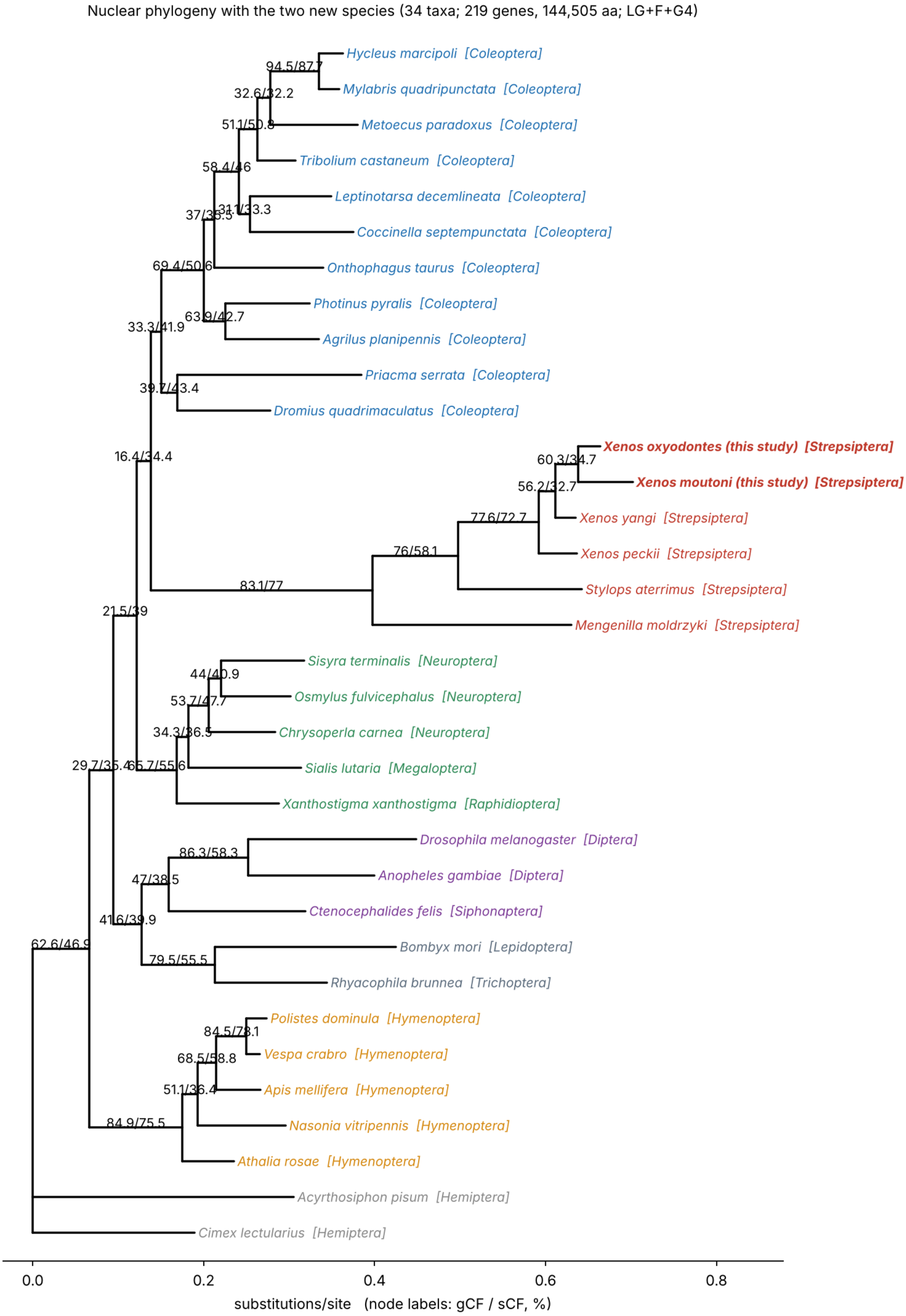


**Figure S15.** Nuclear phylogeny including the two new species (34 taxa; 219 genes, 144,505 aa; LG+F+G4). Genes of *Xenos oxyodontes* and *X. moutoni* were reconstructed from Illumina reads (see Methods). Node labels give gene and site concordance factors (gCF/sCF, %). The topology is that of the 32-taxon tree (Fig. S2) with the two new species as sisters to each other and to *X. yangi*.

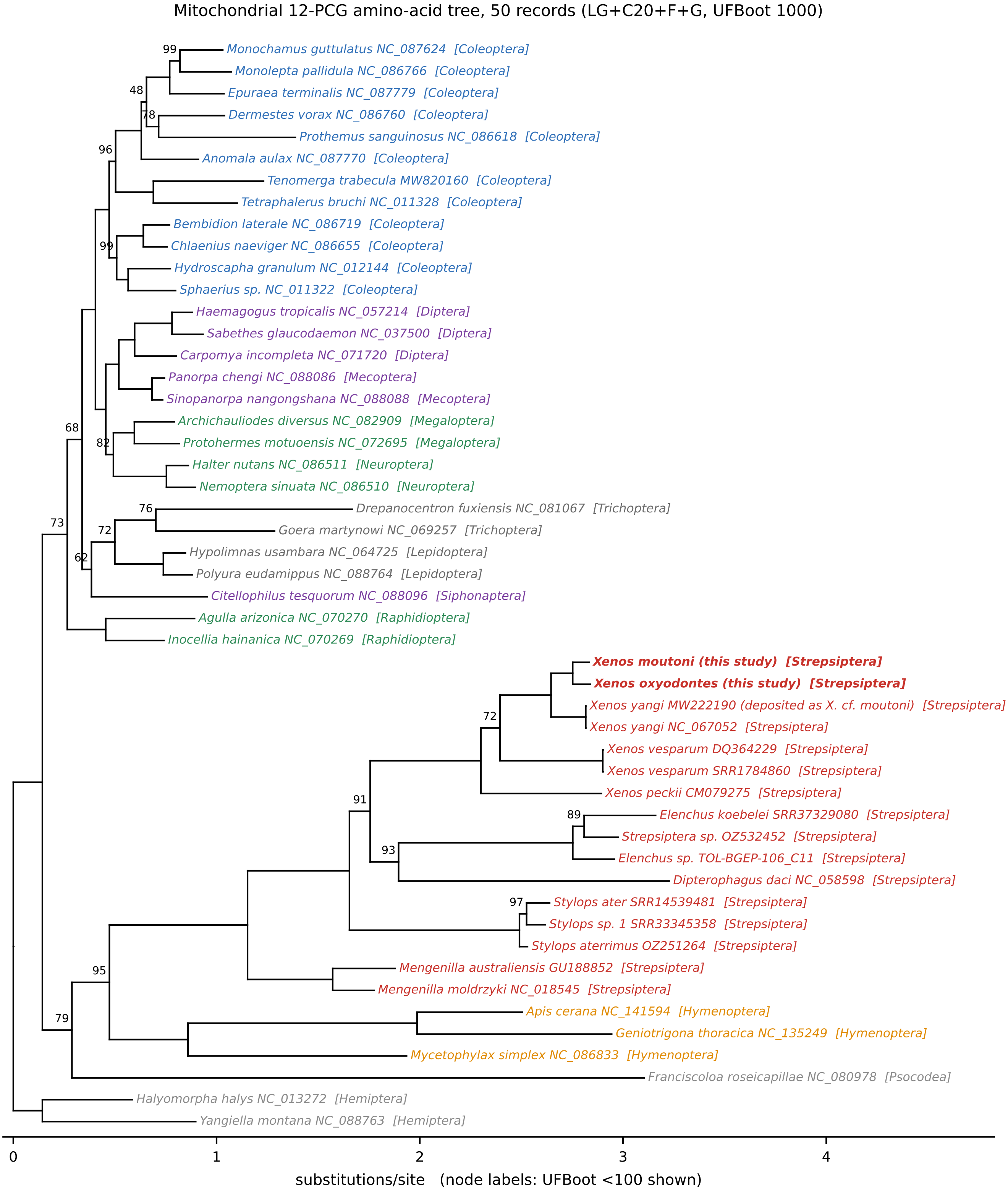


**Figure S16.** Broader mitochondrial phylogeny used for Figs 2 and 3c (50 records: the 44 records (43 terminals) of Fig. S3, the five additional strepsipteran mitogenomes and the louse *Franciscoloa roseicapillae*; 12 PCGs; LG+C20+F+G; UFBoot 1,000, values below 100 shown), rooted with Hemiptera. As in Fig. S3, Strepsiptera group with apocritan Hymenoptera. *Xenos yangi* is represented by the identical records NC_067052 and MW222190 (deposited as *X.* cf. *moutoni*); the *E. koebelei* record is the earlier partial assembly.

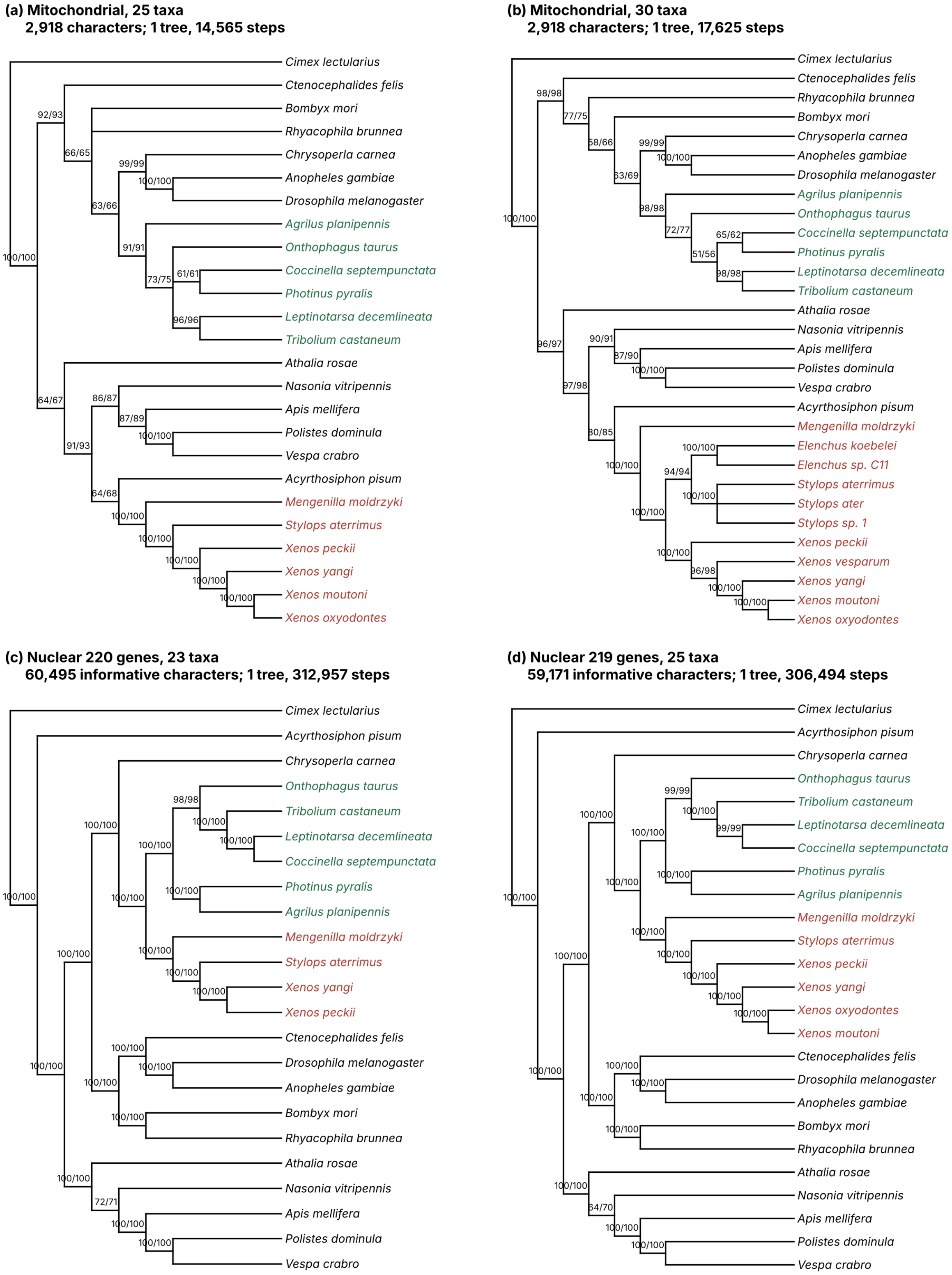


**Figure S17.** Most parsimonious trees of the amino-acid matrices (TNT; unordered, equally weighted characters; gaps as missing data; outgroup *Cimex lectularius*). (a, b) Mitochondrial matrices with 25 and 30 taxa. (c, d) Nuclear matrices with 23 and 25 taxa (parsimony-informative characters only). Each search found a single shortest tree. Node labels give group frequencies (%) from symmetric resampling / jackknifing (1,000 replicates each); groups with frequencies below 50 are collapsed. Red, Strepsiptera; green, Coleoptera.
